# Serum responses to acute vigorous intensity exercise: vesicle analysis with an omics approach

**DOI:** 10.64898/2026.11.26.769386

**Authors:** Md Nasir U. Badal, Adebowale E. Onifade, Tiia Koivula, Joona Neuvonen, Eero Rissanen, Saara Hämälistö, Ilkka H. A. Heinonen

## Abstract

Exercise-induced temporal responses in serum components, such as extracellular vesicles (EVs), remain incompletely characterised.

Here, serum was collected from healthy, physically active participants (n=20; 10 males, 10 females) before and at 3-minutes, 1-hour and 2-hours after a 30-minute cycle ergometer bout performed at 70% of maximal oxygen uptake. EVs were characterised by transmission electron microscopy, nanoparticle tracking analysis and mass spectrometry; serum cytokines were quantified in parallel.

The main effect of time on EV concentration and size was not significant. However, there was a transient decrease in EV size at 1-hour in both sexes. Averaged across post-exercise time points, males had smaller EVs and higher levels of 99 EV cargo proteins and of soluble regulators Tie-2, VCAM-1, Eotaxin and CRP. Platelet-associated EV proteins decreased from 1-hour post-exercise in both sexes and, in the pooled cohort, correlated temporally with vascular and inflammatory cytokines and blood cell counts. Partial least squares analysis indicated that baseline adiposity and fitness influenced EV size shifts mostly in males. Of 518 EV proteins, 19 showed nominally significant sex differences in their response trajectory to exercise. Post-hoc comparisons at 2-hours post exercise identified also several between-sex differences in EV protein cargo, all higher in males. VEGF-D was the only cytokine showing a nominal sex-divergent response.

This study indicates that acute vigorous exercise does not change the concentration of EVs but elicits a change in their size, particularly in men, while there is also a sex-divergence in response to exercise in EV cargo proteins.

## INTRODUCTION

Regular physical activity is widely recognised as a protective factor against many chronic diseases (Bull et al., 2020; Warburton & Bredin, 2017). Epidemiological and prospective follow-up studies consistently report lower risk for e.g. cardiovascular and metabolic diseases (J. Li & Siegrist, 2012), cancer incidence (Kerr et al., 2017) type 2 diabetes (Bassuk & Manson, 2005), depression and anxiety (Rebar et al., 2015), and neurodegenerative disorders such as Alzheimer’s disease (Iso-Markku et al., 2022) among physically active participants. These protective effects are largely attributed to the rapid physiological responses and adaptations that occur in the hours and days following acute exercise (Egan & Sharples, 2023; Kraemer et al., 2017), including reduced resting blood pressure, improved glucose control, favourable lipid profiles, and enhanced mood (Ambelu & Teferi, 2023; Thompson et al., 2001). These benefits are driven by coordinated systemic responses that influence cardiovascular (Bertagnolli et al., 2008; Lavie et al., 2015), metabolic (Gibb & Hill, 2018) and immune functions (Scheffer & Latini, 2020). Acute bouts of exercise mobilise immune cells into the circulation in health (Koivula et al., 2025) and disease (Koivula et al., 2024, 2026; Koivula, Lempiäinen, Rinne, Hollmén, et al., 2023; Koivula, Lempiäinen, Rinne, Rannikko, et al., 2023) and modulate soluble inflammatory mediators, such as cytokines and chemokines, contributing to tissue adaptation and whole-body homeostasis (Egan & Sharples, 2023; Fonseca et al., 2021; MacNeil et al., 2021; Scheffer & Latini, 2020). However, while these cellular and soluble responses have been characterised to some extent, systemic changes and their mechanisms across multiple molecular levels following exercise remain less understood.

Extracellular vesicles (EV) released by cells and tissues, and other lipidated structures such as lipoproteins, are considered as important mediators of intercellular communication (Mimi & Hasan, 2025). EVs are membrane-enclosed particles released by all cell types and present in all biological fluids, including serum (Catitti et al., 2022; Doyle & Wang, 2019; Kargl et al., 2024; Kumar et al., 2024; Mimi & Hasan, 2025). They carry a complex cargo of proteins, lipids, and nucleic acids that can reflect the physiological state and activation status of their cells of origin (Ghadami & Dellinger, 2023; Hánělová et al., 2024; Ma et al., 2023; Ozkocak et al., 2022; Tsering et al., 2024). Physical exercise induces the release of small EVs (100-130 nm) into the circulation, with elevated levels detected immediately after cessation of cycling exercise that return to baseline within 90 minutes of recovery (Frühbeis et al., 2015). These exercise-induced EVs may act as carriers of molecular signals, potentially contributing to immune modulation, metabolic regulation, vascular adaptation, and tissue repair (Heidarzadeh-Asl et al., 2026; Kalluri, 2024; Kumar et al., 2024; Llorente et al., 2024). Previous studies have reported exercise-associated changes in EV concentration, size distribution, surface markers, and cargo composition (Darragh et al., 2021; Mkrtchian et al., 2025); however, findings remain heterogeneous, partly due to differences in study design, analytical approaches, and biological matrices analysed. Circulating EV populations are heterogeneous in size, origin, and cargo, and EV concentration and size distribution are considered biologically interrelated features that may reflect subpopulation dynamics following physiological perturbations such as exercise (Badal et al., 2026; Heiston et al., 2023; Kargl et al., 2024).

Beyond heterogeneity in EV populations, an important but insufficiently addressed aspect of exercise-induced EV responses is their temporal dynamics (Frühbeis et al., 2015; Whitham et al., 2018). Acute exercise triggers dynamic physiological changes that evolve over minutes to hours during recovery, yet many EV studies rely on a single post-exercise time point (Darragh et al., 2021; Lavin et al., 2023; Whitham et al., 2018). Systematic assessment of EV characteristics across multiple post-exercise time points would promote a better understanding of the kinetics of EV release, clearance, and cargo remodelling following acute exercise (Llorente et al., 2024). Moreover, integrating investigation of EV physical properties with molecular profiling approaches, such as mass-spectrometry (MS) based proteomics, is essential for understanding the functional outcome of exercise-induced EVs. This is because EV subpopulations differing in biophysical characteristics, such as size and density, also differ in their cargo composition (Kowal et al., 2016; Silva et al., 2025; Willms et al., 2016). However, how EV physical characteristics relate to cargo remodelling during post-exercise recovery remains largely unexplored. Information on molecular alterations in blood components, induced by exercise, that could be considered as health markers or of anti-tumorigenic or anti-inflammatory nature, could putatively give rise to novel therapy design for pathological conditions described above (Ozerklig et al., 2025).

Biological sex represents an important variable in exercise physiology and immune regulation (Bunsawat & Richardson, 2023; Cortes & De Miguel, 2022). Males and females differ in hormonal profiles, body composition, and inflammatory responses, which may influence EV release and cargo composition (Cortes & De Miguel, 2022). Sex-specific differences have been reported in circulating cytokine responses to exercise, particularly interleukin-6 (IL-6), a key myokine and immune modulator induced by acute physical activity (Bunsawat & Richardson, 2023; Edwards et al., 2006; Mun et al., 2020). Despite and because of this, most exercise-EV studies have been conducted predominantly in male participants or have not been designed to detect sex-specific effects (Darragh et al., 2021; Heiston et al., 2023; Ozerklig et al., 2025; Whitham et al., 2018), and only limited evidence exists on sex-based differences in EV responses to exercise (Kargl et al., 2024). Consequently, it remains unclear whether exercise-induced EV dynamics and EV-associated protein cargo differ between males and females. To address this gap, the present study employed a sex-balanced design with equal numbers of male and female healthy participants.

In this study, we aimed to characterise temporal changes in serum EV physical properties, EV protein cargo, and circulating cytokines following a standardised bout of vigorous cycling exercise, and to explore potential sex-specific differences in these responses in healthy participants. EVs were isolated from serum and characterised with integrated transmission electron microscopy (TEM), nano-particle tracking analysis (NTA), and MS-based proteomics with parallel serum cytokine measurements. Based on previous reports of transient exercise-induced EV responses (Frühbeis et al., 2015; Kargl et al., 2024), we hypothesised that EV physical properties and protein cargo would change transiently during the first hours of recovery, whereas sex differences were examined on an exploratory basis given the limited sample material available.

## METHODS AND MATERIALS

### Study design, participants, and blood sample collection

This study was conducted as an investigator-initiated academic study at Turku University Hospital and Turku PET Centre, Turku, Finland, with data collection conducted between November 2020 and July 2021. All participants provided written informed consent prior to inclusion. The study was performed in accordance with the Declaration of Helsinki and approved by the Ethics Committee of the Hospital District of Southwest Finland. The study represents part of a larger clinical trial (ClinicalTrials.gov identifier: NCT04255758; Koivula et al., 2025).

A total of 20 healthy, physically active participants (10 males and 10 females) were included in the study. Inclusion criteria were age 18-45 years, BMI between 18 and 30 kg/m², and resting blood pressure below 140/90 mmHg. Exclusion criteria included a history of cardiovascular events, medically treated diabetes, smoking or use of tobacco products, excessive alcohol consumption, abnormalities in resting ECG, pregnancy, diagnosed depressive or bipolar disorder, or any chronic condition that could interfere with study outcomes or participant safety. Three female participants reported using hormonal contraceptives, and menstrual cycle phase was not recorded and therefore not controlled for (Koivula et al., 2025).

The study design has been described in detail previously (Koivula et al., 2025). Briefly, VO₂max was first determined using an incremental cycle ergometer test (Vyntus CPX, Vyaire Medical Inc.). Within two weeks, participants performed a single acute exercise session with a total duration of 30 minutes, consisting of a 5-minute warm-up at 50% VO₂max followed by 25 minutes of cycling at 70% VO₂max. Participants were instructed to refrain from strenuous physical activity and to abstain from alcohol and caffeine for 24 hours prior to the study. The 2-hour post-exercise period was spent in supine rest. One participant reached volitional exhaustion after 25 minutes of the total bout and did not complete the full session. For this individual, the interval between the VO₂max test and the exercise session was considerably longer than the intended two weeks owing to disruptions related to the COVID-19 pandemic, and the prescribed power output therefore likely exceeded 70% VO₂max at the time of the session. Heart rate reserve and blood pressure responses remained within the normal range, although peak blood lactate exceeded the group mean by more than 2 SD. This participant was included in all analyses.

Venous blood samples were collected via an intravenous catheter at four time points: before exercise (baseline) and at 3 minutes, 1 hour, and 2 hours post-exercise, with a continuous slow saline infusion used to maintain catheter patency (Koivula et al., 2025). All participants contributed samples at all four time points, except for one female participant for whom venous blood could not be obtained at the 1-hour and 2-hour time points owing to a technical failure of venous access, yielding a total of 78 analysed samples. For complete blood count analysis, blood was drawn into EDTA tubes (BD Biosciences, USA) and cells were analysed at Turku University Hospital Laboratory using flow cytometry (Sysmex XN analyser, Sysmex Corporation, Kobe, Japan), as described previously (Koivula et al., 2025). Lactate concentration was measured at each time point using a Lactate Scout 4 analyser (EKF Diagnostics, Germany). Serum samples used for EV isolation, proteomic profiling, and cytokine analysis were obtained directly from the biobank of this clinical trial (Koivula et al., 2025), in which all participant recruitment, exercise interventions, and blood collection and processing were performed by the clinical research team at Turku University Hospital and Turku PET Centre. Frozen serum aliquots were stored at -80°C until further analysis.

In line with MISEV2023 (Welsh et al., 2024), pre-analytical blood and serum handling details are reported using the MIBlood-EV reporting framework (Lucien et al., 2023) and the completed MIBlood-EV reporting form is provided as a separate Supporting information file.

### Cytokine analysis

Cytokine analyses were performed at Tampere University (Faculty of Medicine and Health Technology, Tampere, Finland). Serum samples stored at -80 °C were shipped frozen on dry ice for analysis. Serum concentrations of 39 inflammatory mediators were measured using an electrochemiluminescence-based multiplex immunoassay, the V-PLEX Human Biomarker 40-Plex Kit (Meso Scale Discovery, Rockville, MD, USA; cat. no. K15209D). The complete list of analytes and their detection limits are provided in Supplementary Table S1. Briefly, serum samples were diluted according to the buffers and dilution factors specified for each of the five assay plates (Proinflammatory Panel 1, Cytokine Panel 1, Chemokine Panel 1, Angiogenesis Panel 1 and Vascular Injury Panel 2; all human), following the manufacturer’s instructions. All plates were run on the same day with identical sample orders; serum samples were analysed in singlicate, and standards and blanks in duplicate. Serum analyte concentrations were determined by reading the plates on a MESO QuickPlex SQ120 instrument using DISCOVERY WORKBENCH 4.0 software, which automatically fits standard curves, calculates analyte concentrations, and flags values outside the quantification range.

### EV enrichment by size-exclusion chromatography

EVs were isolated from serum samples using qEV Single Gen2 70 nm size-exclusion chromatography (SEC) columns (Izon Science, New Zealand) in accordance with MISEV2023 guidelines (Welsh et al., 2024). Prior to sample loading, columns were equilibrated with two column volumes (6 mL) of 0.1 μm-filtered phosphate-buffered saline (PBS) according to the manufacturer’s instructions. A total of 150 μL of undiluted serum was loaded onto each equilibrated column. Following complete sample entry into the column matrix, 700 μL of filtered PBS was added to elute the void volume, which was discarded. Subsequently, six consecutive fractions (a 170 ul, totalling 1020 μL) were pooled directly into a single tube and used for all downstream analyses. Based on our prior work, the identically collected serum fractions are most enriched in EV-associated tetraspanins and contain the lowest levels of soluble protein and lipoprotein contaminants (Badal et al., 2026). Collected EV samples were ultrafiltrated and concentrated using Amicon Ultra centrifugal filter units with a 10 kDa molecular weight cutoff (Merck Millipore, Ireland) by centrifugation at 12000g at 4°C. Protein concentration of the concentrated EV preparations was measured using a NanoDrop spectrophotometer (A280), and aliquots were stored at -80°C until further analysis.

### Transmission electron microscopy

TEM imaging with negative staining was performed to assess sample quality and vesicle appearance. Carbon-coated 200-mesh copper grids were rendered hydrophilic by plasma cleaning using a GloQube Plus glow discharge system (Quorum Technologies, UK). EV samples were fixed in 2% paraformaldehyde (PFA) at room temperature for 2 hours. Five microlitres of the fixed sample were deposited onto the prepared grids and incubated for 5 minutes. Grids were then gently rinsed with filtered water, negatively stained with 1% uranyl acetate for 1 minute, blotted to remove excess solution, and air-dried for 5 minutes. Imaging was performed using a JEM-1400 TEM (JEOL Ltd., Tokyo, Japan) operated at 80 kV and equipped with an SIS Quemesa CCD camera (Olympus, Tokyo, Japan). Representative EV preparations from at least four participants across all four time points for each donor were visualized. TEM images were analysed and cropped to size using Fiji (ImageJ), and figure panels were assembled using Inkscape.

### Nanoparticle tracking analysis

Nanoparticle tracking analysis (NTA) was performed to determine EV size distribution and particle concentration in all of the 78 samples SEC-column enriched samples. Measurements were carried out using a NanoSight NS300 system (Malvern Panalytical, UK) equipped with a 488 nm laser and an sCMOS camera, running NTA software version 3.4 (Malvern Panalytical). Prior to measurement, EV samples were diluted in 0.1 μm-filtered Milli-Q water to achieve a target concentration of 20-100 particles per frame, with dilution factors ranging from 1:250 to 1:750 depending on sample concentration. All measurements were performed at 25°C with a viscosity of 0.9 cP. The camera level and detection threshold were optimised individually for each sample, ranging from 13-15 and 5-12, respectively. Three to five consecutive 60-second video recordings were captured per sample at 25 frames per second and averaged to obtain mean particle size distribution and concentration. For graphical presentation, raw NTA data were compiled in Microsoft Excel. Then, bar graphs were generated in GraphPad Prism (version 10.2), and size distribution curves were visualized in OriginPro 2016. A Savitzky-Golay filter (window size 15, second-order polynomial) was applied to smooth the distribution curves for display purposes only; smoothing did not affect the reported size distribution or concentration values.

### Biotin streptavidin fluoresncence immunoassay (BSFIA)

To confirm SEC-EV enrichment, the tetraspanins CD9 and CD81 were detected in SEC-isolated serum EV samples using a biotin-streptavidin fluorescence immunoassay (BSFIA). To increase epitope accessibility, samples were first treated with 0.1% Triton X-100 (30 min on ice). Samples (2 μg total protein in 100 μL) were then coated overnight at 4 °C onto high-binding 96-well plates (Microlon, 655061, Greiner Bio-One, Germany) and blocked with 1% BSA/PBS for 2 h. Wells were incubated with mouse anti-CD9 (IgG1 κ, clone 209306, MAB1880, R&D Systems, USA) or anti-CD81 (IgG1, clone M38, ab79559, Abcam, UK), both diluted 1:300, or a mouse IgG1 κ isotype control (clone P3.6.2.8.1, 14-4714-85, eBioscience, USA; 1:500) for 2 h. This was followed by biotin-labelled goat anti-mouse IgG (NEF823001EA, PerkinElmer, USA; 1:2500, 1 h) and europium-labelled streptavidin (1244-360, PerkinElmer; 1:1000, 45 min). After addition of enhancement solution (42-04, Uniogen, Finland; 45 min), time-resolved fluorescence was measured with a VICTOR² 1420 Multilabel Counter (Wallac, Finland). All incubations after coating were performed at room temperature, with washes using wash buffer (42-01, Uniogen, Finland) between steps. Samples were measured in technical duplicates. Specific signal was calculated by subtracting the mean isotype control (IgG) signal from the mean CD9 or CD81 signal of each sample. Uncertainty was expressed as the propagated SD of the IgG-corrected signal, combining the SDs of the duplicate marker and isotype control wells, and was scaled by the same normalisation factor as the data. For each participant, IgG-corrected CD9 and CD81 values were expressed as a percentage of the single highest value across both markers and all time points, such that 0% corresponds to the isotype control background and 100% to the highest signal. Negative values, indicating signal below the isotype control background, were retained without adjustment.

### Mass spectrometry-based proteomic analysis of serum-derived EVs

MS-based proteomic analysis was performed at the Turku Proteomics Facility (University of Turku, Finland) on SEC-isolated EV samples. A total of 78 samples were subjected to in-solution digestion. Briefly, samples were dissolved in 8 M urea in 50 mM Tris-HCl (pH 8), reduced with 10 mM dithiothreitol at 37°C for 1 hour, and alkylated with 40 mM iodoacetamide in the dark for 1 hour. Samples were digested overnight with sequencing-grade modified trypsin (Promega) at 37°C. Following digestion, peptides were desalted using a Sep-Pak tC18 96-well plate (Waters, Milford, MA, USA), evaporated to dryness. Prior to analysis, peptides were reconstituted in 0.1% formic acid and loaded onto Evotip Pure tips (Evosep).

LC-ESI-MS/MS analysis was performed on an Evosep One liquid chromatography system (Evosep, Odense, Denmark) coupled to a TimsTOF fleX mass spectrometer (Bruker, Bremen, Germany) equipped with a CaptiveSpray nano-electrospray ionization source. Peptides were separated on a 150 μm x 15 cm x 1.5 μm C18 analytical column (1.5 μm C18 beads, EV1137; Evosep) using a 44-minute, 30 samples per day method with water containing 0.1% formic acid (solvent A) and 99.9% acetonitrile containing 0.1% formic acid (solvent B) as mobile phases. Samples were analysed in random order.

MS data were acquired in data-independent acquisition (DIA) mode using dia-PASEF with Compass 2025 software (Bruker), covering an m/z range of 350-1100. Twenty-five dia-PASEF scans were acquired per cycle with ion mobility windows set between 0.6 and 1.3 V·cm⁻² and accumulation and ramp times of 100 ms.

Raw data were processed using Spectronaut software version 19.4 (Biognosys, Schlieren, Switzerland) with a DirectDIA workflow. Protein identification and label-free quantification were performed using MaxLFQ against the UniProt Homo sapiens database (2025_1) supplemented with a universal protein contaminant database (Frankenfield et al., 2022).

Search parameters included trypsin/P as enzyme with up to two missed cleavages, carbamidomethylation (C) as a fixed modification, and N-terminal acetylation and methionine oxidation as variable modifications. Precursor and protein false discovery rates were controlled at 1%. Data was normalized using local normalization in Spectronaut prior downstream analysis.

### Data processing, analysis, and visualisation software

Data analysis was done using the Python programming language version 3.11, JAMOVI (2.7.6), and GraphPad Prism 10.2. In addition to EV size and concentration data, a total of 518 proteins, 34 cytokines, and 12 complete blood count parameters types were analysed using a combination of statistics, machine learning and pathway enrichment tools.

Of 1,422 protein groups identified, 116 were flagged as common contaminants (keratins and keratin-associated proteins, trypsin, and bovine milk and serum proteins) and removed, leaving 1,306 proteins for analysis, together with 39 cytokine analytes (across the five V-PLEX panels, VEGF-A and IL-8 were each measured on two separate panels). Missing values accounted for 44.2% of protein measurements (46,143 of 104,480) and 11.6% of cytokine measurements across the four time points. To preserve balance between sex groups and to prevent imputed values from exceeding the number of empirically measured values for any variable, proteins with more than 6 missing values overall (>30% of 20 participants) or more than 3 within a sex group (>30% of 10 participants) were excluded. For cytokines, thresholds of more than 4 missing values overall or more than 2 within a sex group (>20%) were applied, reflecting the higher completeness of the immunoassay data. Variables meeting these criteria at every time point were retained and remaining missing values were imputed using a k-nearest neighbours imputer applied to log-transformed data. Imputation accuracy was assessed by cross-validation, and preservation of between-sex differences was confirmed by correlating male-female differences before and after imputation (proteins r = 0.997; cytokines r = 0.998; Supplementary Figure 6). VEGF was measured on two of the five immunoassay plates; the two measurements were highly concordant (r = 0.995) and values from the plate carrying VEGF-C and VEGF-D were retained.

Repeated measures ANCOVA model with Greenhouse-Geisser correction was used to investigate temporal changes in extracellular vesicles, proteins, and cytokines in response to exercise. These temporal changes are described by three main effects; main effect of time (changes occurring independent of sex differences over time), main effect of group x time interaction (the trajectory of change differ between sex over time), and main effect of group (difference between sex averaged over time). Baseline values were used as covariates in the model. Furthermore, their temporal relationships were determined using a repeated measures correlation model.

Exploratory Partial Least Squares (PLS) regression (number of components = 2) was used to determine the influence (Variable Importance in Projection) of body metrics and fitness on EV response to exercise. It maximizes the covariance between the linear combinations of the predictors (baseline biophysical and fitness metrics) and our response variable (change in EV concentration and size).

Protein and cytokine pathway enrichment analysis was performed using 2026 curated Gene Matrix Transposed (.gmt) files retrieved from Reactome, Kyoto Encyclopedia of Genes and Genomes (KEGG), and Gene Ontology (GO) Biological Processes databases. A Monte Carlo permutation method (*N*=10,000 iterations) was then applied against our measured background protein and cytokine panel to obtain the enrichment ratio (observed/expected) and the empirical p-value. Pathways with enrichment ratio > 1 were considered enriched and those < 1 depleted. To account for multiple comparisons, adjusted p-values (*q*) were computed using the Benjamini-Hochberg method, with an alpha level set to < 0.05. Effect sizes (partial *η²_p_* or general *η²G* eta-squared ≥ 0.14) are reported alongside p-values to avoid type II error omission of biologically informative trends especially when adjusted p-value (*q*) or FDR (False discovery rate) correction threshold is not met.

## RESULTS

### Participant characteristics

Baseline physiological and anthropometric characteristics stratified by sex are presented in **Table 1** (Koivula et al., 2025). Males had significantly greater fat-free mass and lower body fat percentage than females, and had higher absolute maximal power output, maximal heart rate, and VO₂max relative to body mass. When normalised to fat-free mass, VO₂max was similar between the sexes, as was maximal power expressed per kilogram of body mass. Age did not differ significantly between sexes (p = 0.064) but was included, together with body composition and fitness measures, as a baseline metric in the partial least square (PLS) analysis. These baseline characteristics were considered when interpreting the sex-specific associations between EV characteristics over timeand fitness/adiposity profiles.

**Table 1.** Baseline physiological and anthropometric characteristics of participants stratified by sex (mean ± SD).

| **Variable** | **Males (n = 10)** | **Females (n = 10)** | **p-value** |
|---|---|---|---|
| **Anthropometrics** |  |  |  |
| Age (years) | 26.3 ± 6.8 | 32.9 ± 8.5 | 0.064 |
| Height (cm) | 179.5 ± 4.5 | 165.4 ± 6.0 | <0.001 |
| Body mass (kg) | 82.4 ± 10.1 | 67.4 ± 7.3 | 0.002 |
| BMI (kg/m<sup>2</sup>) | 25.5 ± 2.1 | 24.6 ± 2.4 | 0.393 |
| Body fat (%) | 15.7 ± 3.7 | 27.6 ± 3.2 | <0.001 |
| Fat free mass | 69.3± 6.9 | 48.7± 4.7 | <0.001 |
| Waist circumference (cm) | 84.8 ± 11.3 | 79.7 ± 10.8 | 0.320 |
| **Cardiovascular** |  |  |  |
| Resting heart rate (bpm) | 60.5 ± 7.3 | 63.0 ± 8.4 | 0.486 |
| Systolic BP (mmHg) | 117 ± 6 | 112 ± 6 | 0.109 |
| Diastolic BP (mmHg) | 60 ± 9 | 67 ± 5 | 0.046 |
| **Fitness test measurements** |  |  |  |
| VO<sub>2</sub>max (mL/kg/min) | 45.1 ± 4.5 | 40.1 ± 4.0 | 0.022 |
| VO<sub>2</sub>max (mL/kg FFM/min) | 53.5 ± 4.7 | 55.4 ± 4.8 | 0.405 |
| Maximal heart rate (bpm) | 197 ± 9 | 187 ± 8 | 0.031 |
| Maximal power, Wmax (W) | 280 ± 41 | 209 ± 34 | <0.001 |
| Maximal power (W/kg) | 3.6 ± 0.4 | 3.3 ± 0.4 | 0.124 |

*BP = blood pressure; BMI = body mass index; FFM = fat-free mass; VO<sub>2</sub>max = maximal oxygen uptake; Wmax = maximal power output. p-values from independent samples t-test.*

### Temporal changes in extracellular vesicle characteristics

Representative TEM images of EVs, isolated from healthy participant sera, confirmed the presence of various vesicle sizes and morphologies, including the typical round cup-shaped morphology (Figure 1A and Supplementary Figure 1A). In the BSFIA assay, tetraspanin signal was increased in SEC-isolated EV samples compared to plain serum, with CD9 as the predominant tetraspanin detected; CD81 signal was detected with moderate expression and increase and variability between samples, consistent with known heterogeneity in EV tetraspanin composition (Supplementary Figure 2A-D). However, it must be noted that in addition to EV populations, all the samples are likely to contain other co-enriching serum particles, such as lipoproteins, the isolated effects of which are difficult to separate from overall observations. In both sexes, NTA demonstrated that EV size distribution was positively skewed across all time points, with approximately 95% of vesicles ranging between 50-150 nm. Representative NTA size distribution traces and concentration profiles from a single participant are shown in (Figures 1B and 1C); data from additional participants are provided in Supplementary Figure 1B and C. All participants exhibited a positively skewed EV size distribution at each time-point (Figure 1D). To account for the skewness, their median EV size was used for statistical analyses.

**Figure 1.**
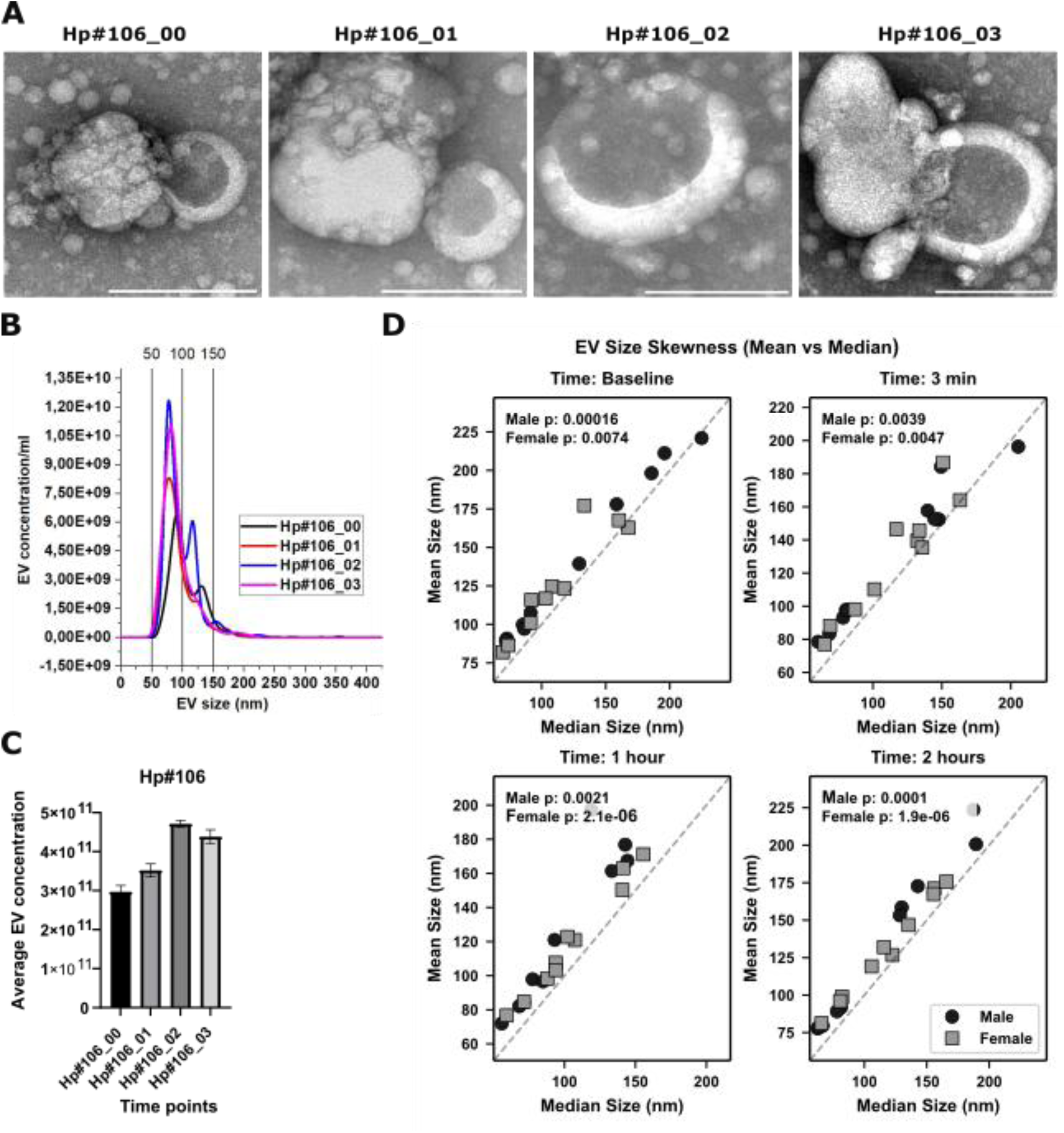
EV physical characteristics and alterations following acute exercise. (A) Representative transmission electron microscopy (TEM) images of EVs isolated from healthy participant (Hp) serum, illustrating vesicle morphology and size distribution across time points; the scale bar in the TEM images represents 200 nm. (B) Representative EV size distribution profile measured by nanoparticle tracking analysis (NTA) from a single participant across time points, showing a positively skewed distribution with most vesicles ranging between 50 and 150 nm. (C) Representative EV concentration across time points measured by NTA from the same participant; representative NTA profiles from additional participants are provided in Supplementary Figure 1. Error bars represent ± 1 standard error of the mean (SEM), coming from 3 consecutive technical video recordings in the same run (captures). (D) Comparison of mean versus median EV size, demonstrating persistent positive skewness at all time points. Median EV size was used for subsequent analysis due to the positively skewed size distribution. Hp denotes the healthy participant.

Main effect of time (*F* (1,18) = 1.22, *p* = 0.31, η²G = 0.008) was insignificant for EV concentration neither were there any significant post-hoc findings (Figure 2A). Although main effect of time for EV size was insignificant (*F* (1,18) = 0.52, *p* = 0.57, η²G = 0.017) however, post-hoc findings together with an exploratory line plot of the mean EV size by time points revealed a transient decrease between 3 min and 1 h (mean difference = +13.33nm, SE = 4.57, *q* = 0.029) and an increase between 1 h and 2 h (mean difference = -13.53nm, SE = 5.45, *q* = 0.048) which were independent of sex (Figure 2B). There was no significant sex difference in the overall trajectory (time x group interaction effect) of shifts in EV concentration (*F* (1,18) = 0.31, *p* = 0.75, η²G = 0.002) and EV size (*F (*1,18) = 0.214, *p* = 0.77, η²G = 0.007) in response to exercise (Figure 2A and 2B). Main effect of group (*F* (1,18) = 0.69, *p* = 0.42, η²G = 0.032) was insignificant for EV concentration (Figure 2C). Averaged across time points, male participants had a significantly lower EV size than females post-exercise (Main effect of group) (mean difference _(male – female)_ = +17.4nm, SE = 5.91, *F* (1,18) = 8.63, *q* = 0.009, η²G = 0.182) (Figure 2D). Descriptively, when individual responses were considered, EV concentration was noted to be increased in 15 out of 20 participants at any/some timepoint post-exercise (Supplementary Figures 1B).

**Figure 2.**
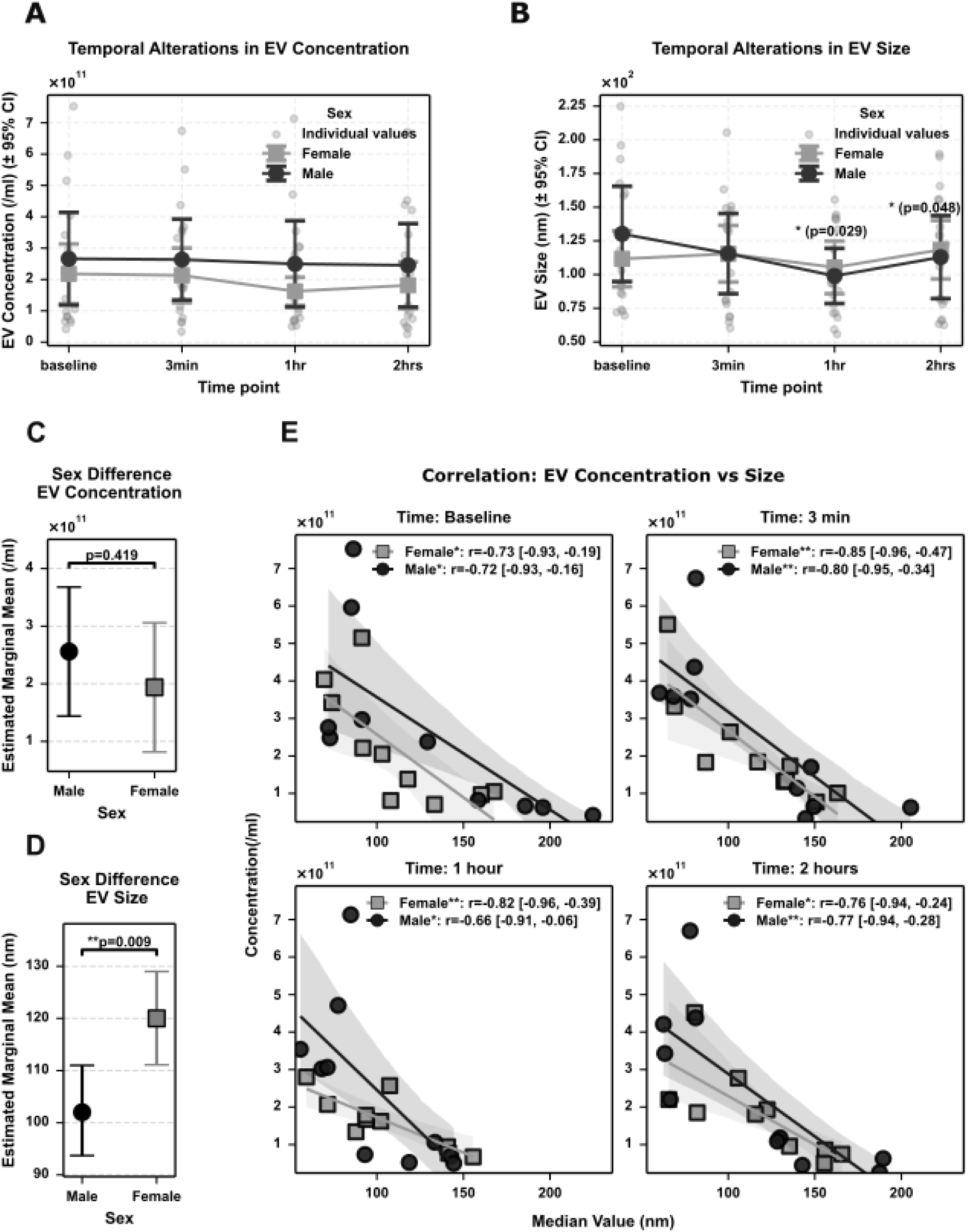
Temporal changes in EV response to exercise. (A) Changes in mean EV concentration (number/ml) over time. No significant main temporal effect. (B) Changes in mean of median EV size (nm) over time. No significant main temporal effect, however, a significant (*q* = 0.029) transient drop in size independent of sex at 1 h on post-hoc analysis. Median EV size of each participant was used in analyses; thus, the temporal shifts represent the mean of their median sizes and the corresponding confidence interval. (C) Sex differences in estimated marginal mean (EMM) EV concentration (*q* = 0.42) (main effect of group) (D) Sex differences in EMM of median EV size (*q* = 0.009). (E) Inverse correlation between EV concentration and median EV size by sex across time points (r > 0.5, 95% CI > 0, *q* < 0.05).

An inverse correlation (n = 20) between EV concentration and median EV size was observed at baseline (*r* = -0.77 [-0.86, -0.32], *p* = 0.02), which remained consistent at 3 min (*r* = -0.80 [-0.92, -0.56], *p* = 0.006), 1 hour (*r* = -0.66 [-0.84, -0.26], *p* = 0.04), and 2 hours (*r* = -0.77 [-0.90, -0.47], *p* = 0.009) post-exercise. This relationship was consistent in both males (n = 10) and females (n = 10) (Figure 2E). In contrast, no significant correlation was observed between changes in EV concentration and changes in EV size post-exercise.

### Temporal changes in protein and cytokine responses to exercise

A total of 72 proteins had significant main effect of time however, only 10 survived the stringent FDR correction. These 10 proteins were mostly associated with blood homeostasis. Top of these were; Fermitin family homolog 3 (*F* (1,18) = 41.25, *q* < 0.0001, η²*p* = 0.70, mean difference (_male) 3min - 2h_ = +123.917, SE = 21.961), Guanine nucleotide-binding protein G(i) subunit alpha-2 (*F* (1,18) = 16.47, *q* < 0.001, η²*p* = 0.48, mean difference (_male) 3min - 2h_ = +46.339, SE = 13.297), Platelet glycoprotein Ib beta chain (*F* (1,18) = 20.99, *q* = 0.0011, η²*p* = 0.54, mean difference (_male) 3min - 2h_ = +330.818, SE = 73.013), and Integrin alpha-IIb (*F* (1,18) = 17.56, *q* = 0.0011, η²*p* = 0.49, mean difference (_male) 3min - 2h_ = +113.49, SE = 25.793) (Figure 3A). However, in both sexes they were notably decreased after 3 min post-exercise. Tumour necrosis factor receptor superfamily member 1B (TNFRSF1B/TNFR2), which also had significant time effect (*F* (1,18) = 15.04, *q* < 0.002, η²*p* = 0.46) was however increased at 2 h (mean difference = +1394.435, SE = 247.891, *q* = 0.0078) especially driven by its increase in males. While the main effect of time is independent of sex differences, it is important to know which sex is likely driving the temporal alteration. This is particularly important when interpreting the temporal findings for TNFRSF1B/TNFR2 which also has a group x time interaction effect.

**Figure 3.**
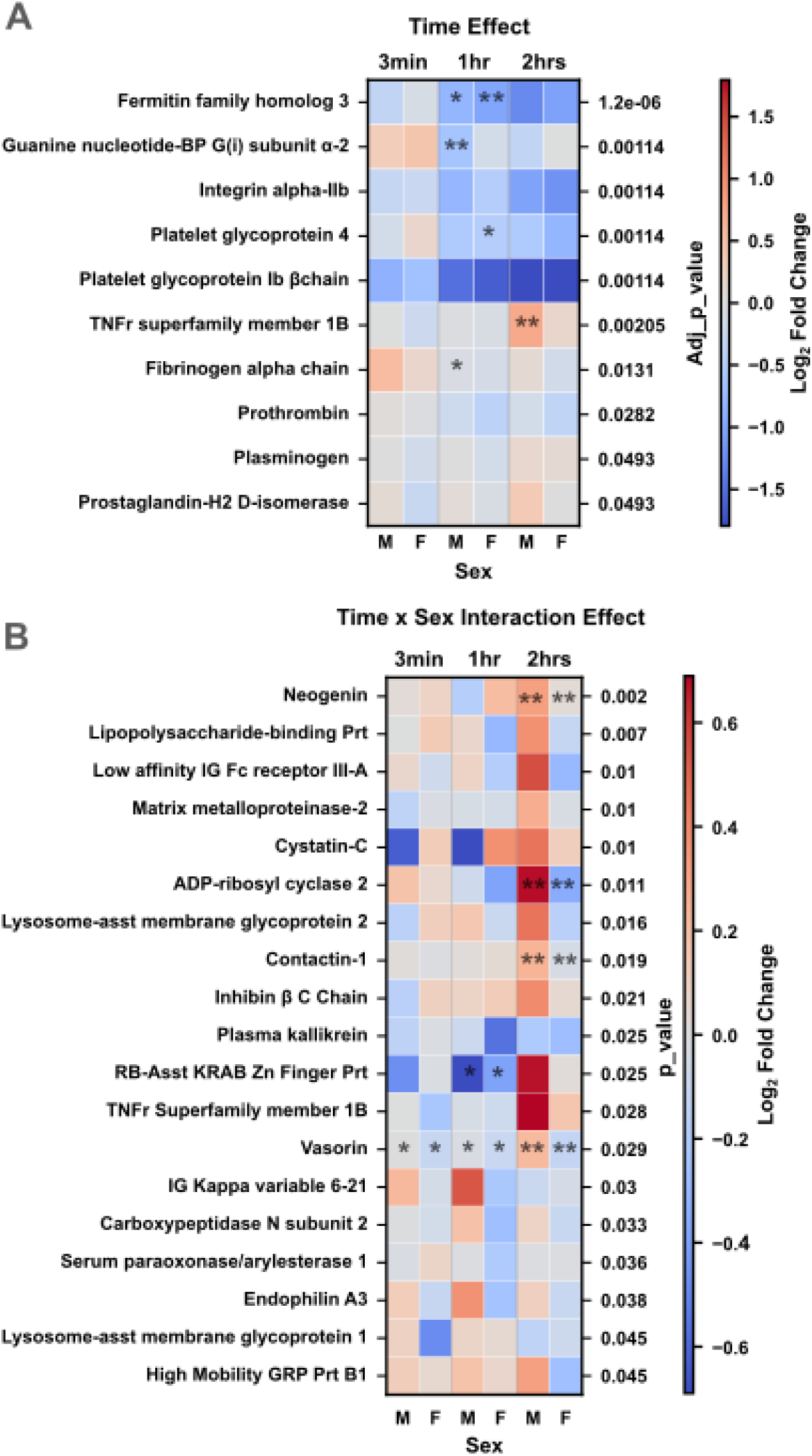
Temporal changes in EV protein cargoes. (A) Haemostasis related proteins whose alteration was independent of sex (Main effect of time) (B) Sex divergent responsive proteins with a nominal time × sex interaction effect. For each heatmap, the p-values of its main temporal effect for each protein are displayed on the right y-axis while the asterixis only indicate the significant post-hoc findings at the specific time point within sex groups for main effect of time, and between sex groups for main effect of group x time. The log2 fold change for each timepoint is calculated as change from the baseline. Asterisks denote: (\**q* < 0.05, \*\**q* < 0.01, \*\*\**q* < 0.001, \*\*\**q* < 0.0001). Abbreviations used; Prt: Proteins, Asst: Associated, TNFr Tumour necrosis factor receptor

In contrast, when analysing proteins that exhibited sex differences in their overall trajectory (time × sex interaction effect), a total of 19 proteins were detected (*p* < 0.05, *η²_p_* ≥ 0.15) but they did not retain significance after FDR correction (Figure 3B). For most of these proteins, post-hoc analysis and a heatmap of their alteration trajectory revealed a notable increase in their concentration in males compared to females 2 h post-exercise. These included e.g. Neogenin, a receptor molecule described in skeletal and neuronal context (mean difference _(male – female)_ = +73.81, SE = 13.72, *q* = 0.008), ADP-ribosyl cyclase 2, an enzyme involved in calcium signalling regulation (mean difference _(male – female)_ = +137.77, SE = 21.96, *q* = 0.006), Contactin-1, a neuronal membrane protein (mean difference _(male – female)_ = +118.48, SE = 21.59, *q* = 0.008), and Vasorin, a transmembrane glycoprotein with functional role in vascular smooth muscle cells (mean difference _(male – female)_ = +299.73, SE = 53.54, *q* = 0.008) (Figure 3B).

Regarding the main effect of group, 181 proteins exhibited significant sex difference in their average concentration across time points post-exercise. Of these, 99 survived FDR correction (complete lists available in the online data dashboard; see data availability). Those exhibiting the greatest group effect were Receptor-type tyrosine-protein phosphatase gamma (*F* (1,18) = 59.88, *q* < 0.0002, η²*p* = 0.77), Neural cell adhesion molecule 1 (*F* (1,18) = 50.93, *q* < 0.0003, η²*p* = 0.74), and Probable non-functional immunoglobulin kappa variable 1D-37 (*F* (1,18) = 46.99, *q* < 0.0004, η²*p* = 0.73). They were increased in males compared to females. Similarly, the soluble factors in the serum, Tie-2 (F (1,18) = 31.88, *q* = 0.017, η²*p* = 0.64), VCAM-1 (F (1,18) = 20.84, *q* = 0.017, η²*p* = 0.54), Eotaxin (F (1,18) = 11.92, *q* = 0.023, η²*p* = 0.39), and CRP (F (1,18) = 8.81, *q* = 0.042, η²*p* = 0.33) showed significantly higher average concentrations in males than females post-exercise (main effect of group, Supplementary Figure 3).

Enrichment analysis of the proteins with a significant time effect showed nominal enrichment in platelet and haemostatic pathways, including platelet activation and aggregation (enrichment ratio = 4.23, *p* = 0.0004) and Glycoprotein Ib-IX-V activation signalling (enrichment ratio = 18.75, *p* = 0.0002), the latter reflecting the platelet surface receptor complex that mediates von Willebrand factor binding and adhesion. Nominal enrichment was also observed for the broader term monoatomic ion transport (enrichment ratio = 10.20, *p* = 0.0001) (Figure 4A). In tandem, cytokines correlating with these proteins exhibiting significant time effect were nominally enriched in cell surface receptor protein tyrosine kinase signalling pathway (enrichment ratio = 1.83, *p* = 0.029) and cellular response to vascular endothelial growth factor stimulus (enrichment ratio = 1.83, *p* = 0.030) (Figure 4B).

**Figure 4.**
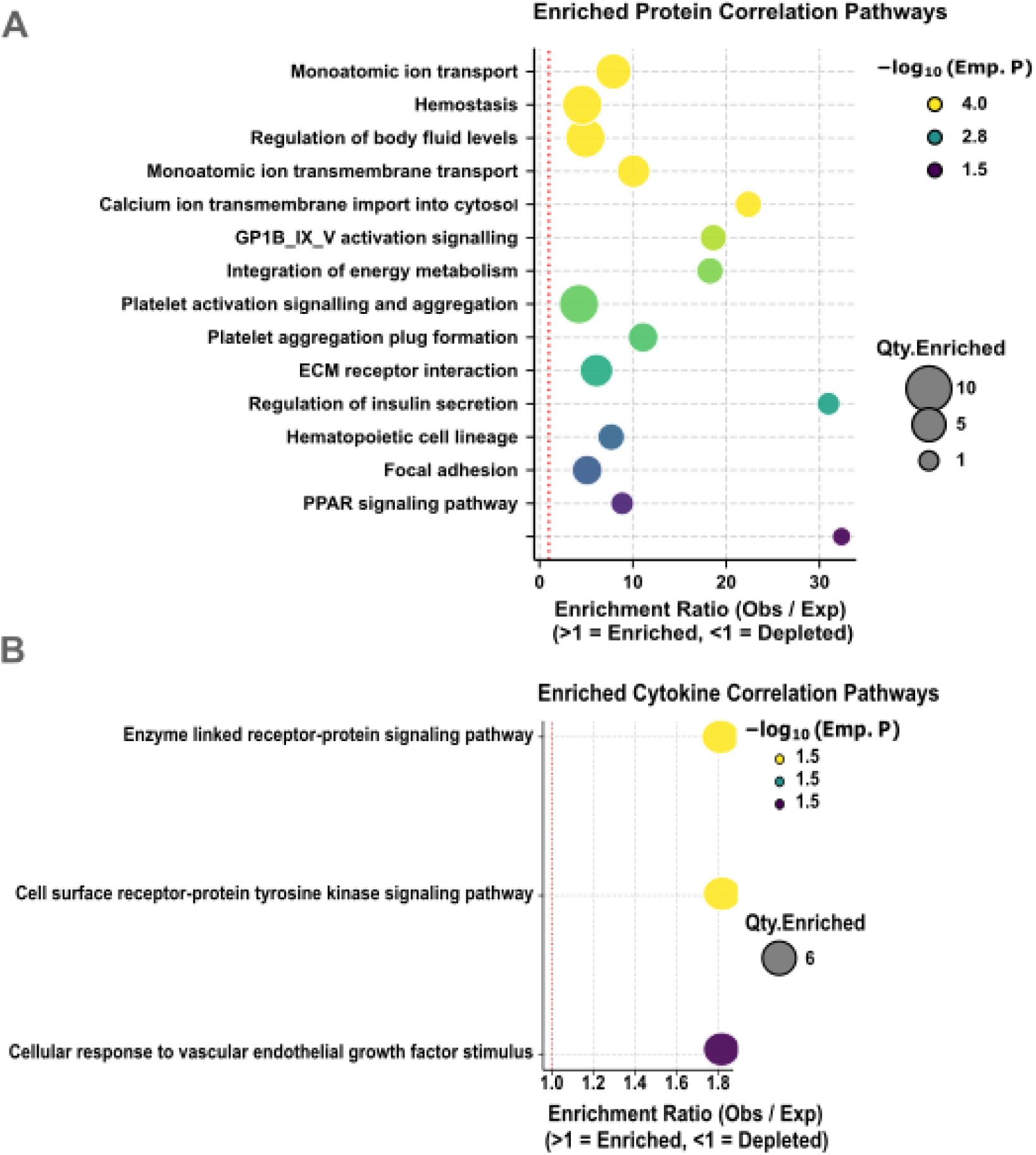
Pathway enrichment analysis of temporally correlated EV proteins and cytokines. (A) EV proteins enriched in platelet activation and aggregation, and blood coagulation, signalling pathways. (B) Cytokines enriched in cell surface receptor tyrosine kinase and vascular endothelial growth factor (VEGF) signalling pathways. The legend on the right shows the number of molecules in each signalling pathway represented among the candidate proteins or cytokines. Bubble size reflects this number, and pathways are ranked vertically by the likelihood of enrichment not occurring by chance (-log10 (Empirical p_value)). Colour legend reflects the minute differences in significance between the pathways. Observed count is the actual number of proteins from our differentially expressed list of proteins or cytokines enriched in a specific pathway, while the expected count is the average number found in the pathway by randomly drawing from our background list of proteins or cytokines over multiple Monte Carlo permutations (*N* = 10,000).

In contrast, pathway enrichment analysis of the 19-candidate sex-divergent proteins revealed nominal enrichment in innate immune regulatory pathways, including regulation of leukocyte proliferation (enrichment ratio = 8.51, *p* = 0.0008), natural killer cell degranulation (enrichment ratio = 27.40, *p* = 0.0015), IL-4 and IL-13 signalling (enrichment ratio = 5.88, *p* = 0.013), and activation of matrix metalloproteinases (enrichment ratio = 10.96, *p* = 0.012) (Supplementary Figure 4).

In parallel to temporal changes in EV cargo proteins, 16 cytokines had significant post-exercise alteration regardless of sex (main effect of time). However, only 14 of this survived FDR correction. These included mostly chemokines and vascular growth factors such as PlGF (*F* (1,18) = 19.88, *q* < 0.0001, η²*p* = 0.53, mean difference (_male) 3min - 2h_ = +0.833, SE = 0.189), MDC (*F* (1,18) = 22.76, *q* < 0.0001, η²*p* = 0.56, mean difference (_male) 3min - 2h_ = +65.826, SE = 27.262), and IL-16 (*F* (1,18) = 27.68, *q* < 0.0001, η²*p* = 0.61, mean difference (_male) 3min - 2h_ = +16.777, SE = 5.768) (Figure 5A). However, in both sexes they began decreasing 3 min post-exercise.

**Figure 5.**
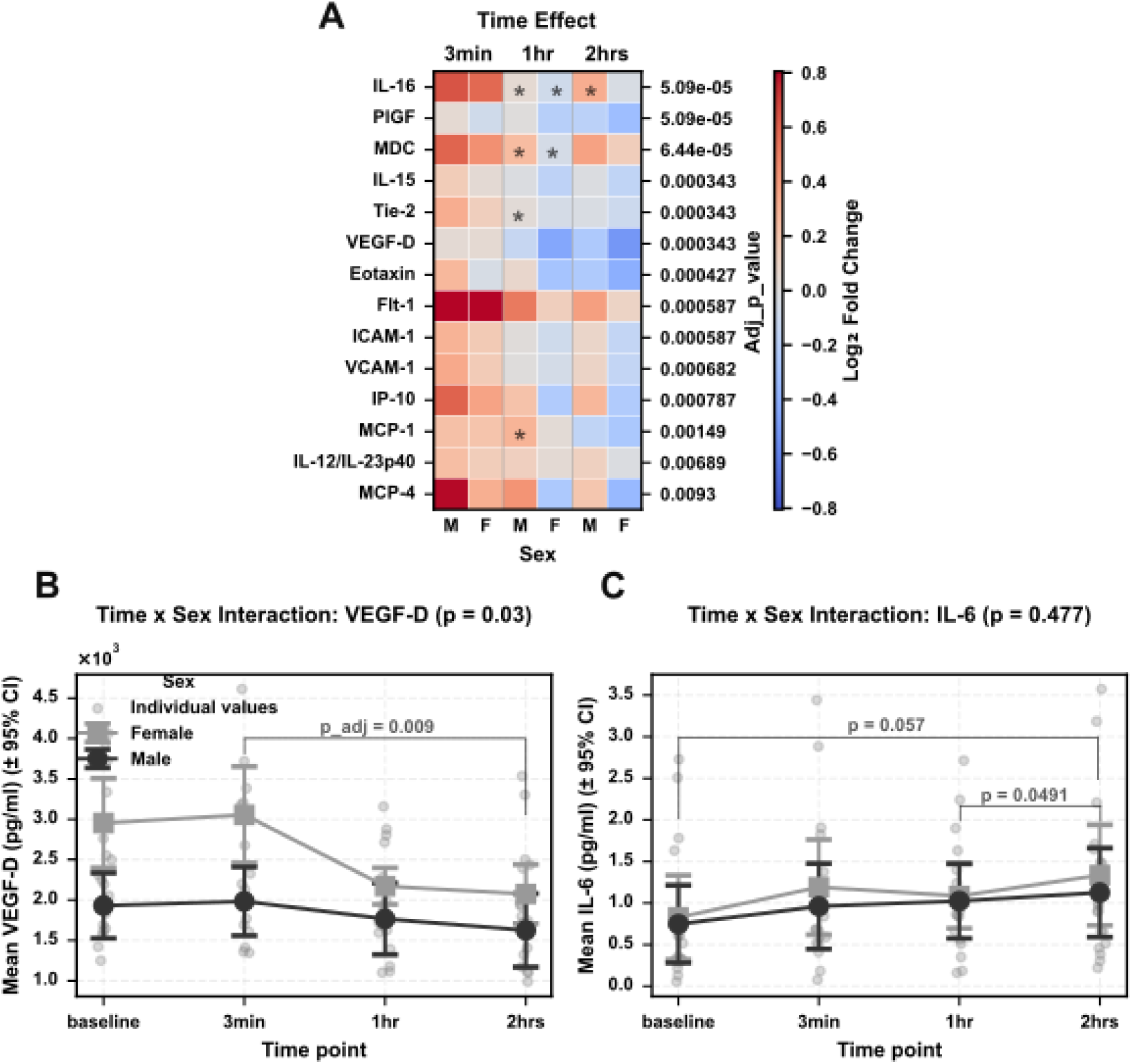
Temporal changes in circulating cytokines following acute exercise. (A) Platelet adhesion and communication related cytokines whose alteration was independent of sex (Main effect of time) (B) VEGF-D as the only cytokine exhibiting a nominal time × sex interaction effect (p=0.03), however, post-hoc analysis showed a significant decrease in females from 3min to 2h (p=0.009). (C) IL-6 had no significant time x group interaction effect (0.477) however, a nominal effect of time (0.057) was observed especially in females (0.0491) between 1h and 2h on post-hoc analysis. For the heatmap, the p-values of the main temporal effect of time are displayed on the right y-axis for each cytokine while the asterixis only indicate the significant post-hoc findings at the specific time point within sex groups for main effect of time. The log2 fold change for each timepoint is calculated as change from baseline. (*q < 0.05, **q < 0.01, ***q < 0.001, ***q < 0.0001).

VEGF-D was the only cytokine that showed a nominally significant sex difference in its response trajectory to exercise (time x group interaction effect); however, it did not survive strict FDR correction (F (1,18) = 4.23, *p* = 0.03, η²*p* = 0.19) (Figure 5B). IL-6, which is consistently reported to increase following acute exercise (Nash et al., 2023), showed a progressive rise across the recovery period, with concentrations higher than baseline in nearly all participants at 2 hours post-exercise. This increase reached only marginal significance in the repeated-measures model (F (1,18) = 3.71, *p* = 0.057, η²*p* = 0.15), with a post-hoc increase from 3 minutes to 2 hours within females (mean difference (_female) 3min - 2h_ = -0.252, SE = 0.12). No significant group or group x time effect was observed, indicating a comparable IL-6 response in males and females and an internal control of the exercise effect according to earlier reports by others (Figure 5C).

### Temporally Correlated proteins, cytokines, and blood cells and their enriched pathways

To determine which cytokines and blood cell parameters were temporally associated with changes in proteins, repeated measure correlation analyses were performed. To maximise its statistical power, participants were pooled as a unit (n = 20) and a within-subject rank-based repeated measures correlation was carried out. Significant correlations between temporal changes in cytokines, blood cells, and EV proteins were observed post-exercise. Pertaining cytokine and protein, significant correlations at baseline were between platelet factor 4 and MCP-4 (*r* = 0.88, [0.70, 0.95], *q* = 0.01) and alpha-1-1acid glycoprotein 2 and SAA (*r* = -0.85, [-0.94, -0.64], *q* = 0.04) (interactive dashboard; see data availability statement). Post-exercise, those cytokines and proteins that exhibited significant main effect of time were the most correlated. These were the platelet-associated proteins, including Integrin alpha-IIb (ITGA2B/CD41), Fermitin family homolog 3, and Glycoprotein Ib alpha chain (GP1BB/CD42), which showed positive temporal associations with Eotaxin, PlGF, VCAM-1, CRP, VEGF-D, Flt-1, SAA1, and Tie-2 (*r* > 0.5, 95% CI > 0, *q* < 0.05) (Figure 6A). Same proteins and cytokines formed positive correlations with blood cell types (thrombocytes, lymphocytes, monocytes, leukocytes, basophils, erythrocytes, and eosinophils) (*r* > 0.5, 95% CI > 0, *q* < 0.05) (Figures 6B and 7A). No significant baseline correlation between proteins and blood cell types survived FDR correction (interactive dashboard; see data availability statement). Regarding protein association with EV size and EV concentration, only histone type 2A significantly correlated with temporal changes in EV size (*r* = -0.58 [-0.75, -0.32], *q* = 0.043) (Figure 7B).

**Figure 6.**
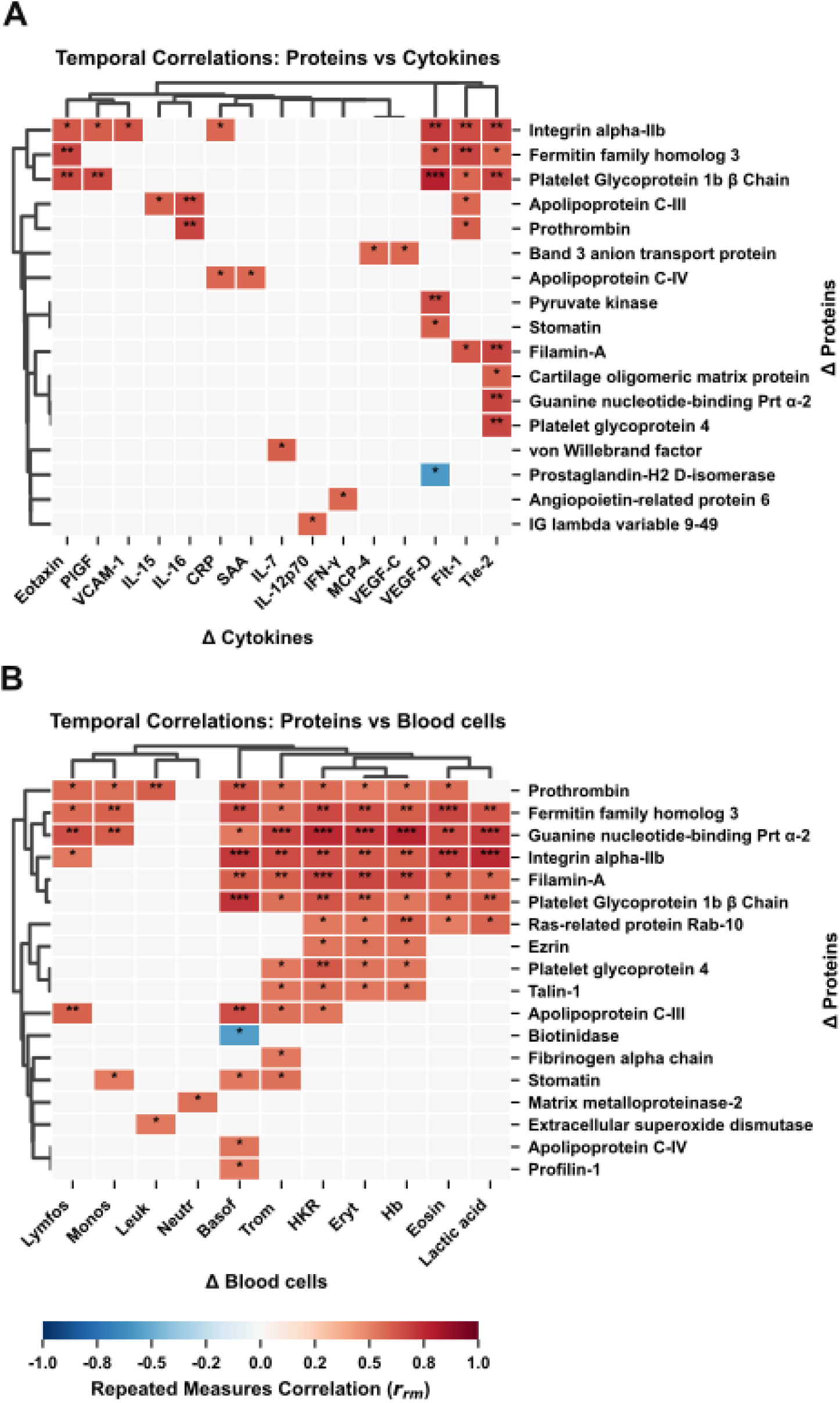
Temporal correlations between EV proteins, cytokines, and blood cells following acute exercise. Within-subject rank-based repeated measures correlation analysis showing significant relationships between temporal changes in (A) EV proteins and cytokines, and (B) EV proteins and blood cells. Male and female were pooled as a single unit (n = 20). Correlations with |r| ≥ 0.5, a 95% confidence interval not crossing zero, and *q* < 0.05 are shown (\**q* < 0.05, \*\**q* < 0.01, \*\*\**q* < 0.001, \*\*\**q* < 0.0001).

**Figure 7.**
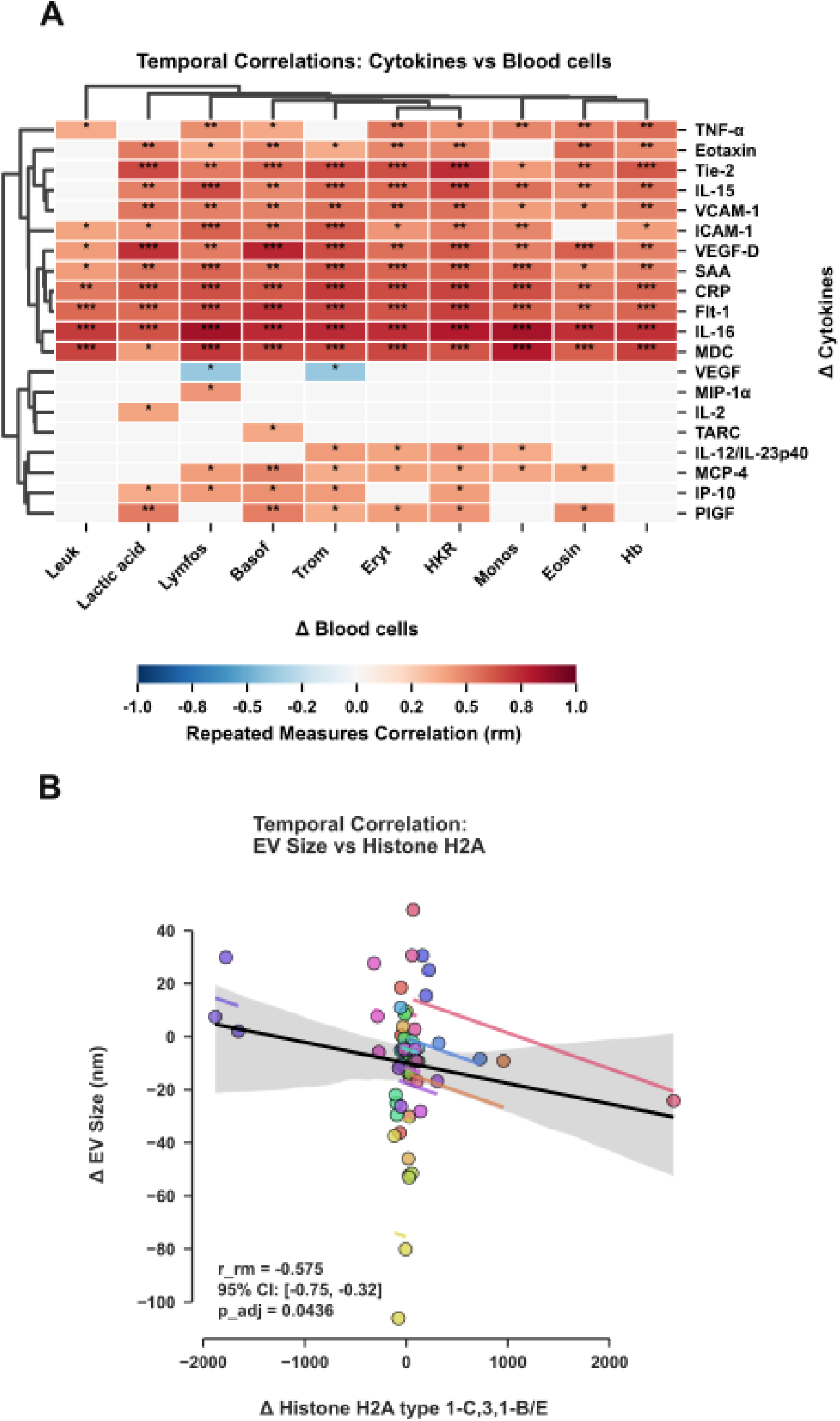
Temporal correlations between blood cells, cytokines, and EV size. Within-subject rank-based repeated measures correlation analysis showing significant temporal correlations between (A) changes in blood cells and cytokines, and (B) changes in EV size and histone H2A concentration, showing an inverse correlation: increases in histone H2A levels were associated with decreases in EV size. Male and female were pooled as a single unit (n = 20). Correlations with |r| ≥ 0.5, a 95% confidence interval not crossing zero, and *q* < 0.05 are shown (\**q* < 0.05, \*\**q* < 0.01, \*\*\**q* < 0.001, \*\*\**q* < 0.0001).

The proteins correlating with cytokines were similarly enriched in blood homeostasis pathways as those with significant main effect of time (Figure 4A).

### Influence of fitness and body metrics on EV dynamics

Exploratory partial least squares (PLS) regression analysis (number of components = 2; Supplementary Figure 5) showed that waist circumference and age are likely relatively higher (VIP score > 1) contributors to post-exercise variation in female EV concentration, while body fat percentage, VO_2_max, systolic blood pressure, and heart rate were more likely contributors in males (Figure 8A). However, a scatter plot of shifts in EV concentration against PLS component 1 scores, revealed no clear directional trend in either sex (Figure 8B). Conversely, in males only, body fat percentage, VO_2_max, waist circumference, and diastolic blood pressure were the most likely contributors (VIP score > 1) to post-exercise variations in EV size (Figure 9A). This is despite female participants having a higher baseline adiposity. A scatter plot of shifts in EV size against these male biophysical metrics as PLS component 1 scores further showed an inverse relationship (Figure 9B). In contrast, a combination of similar female metrics (VIP score < 1) had a positive relationship with EV size shifts. PLS component 1 displayed the sex differences in baseline biophysical metrics and fitness by separating males and females into different clusters on opposite ends of the regression line.

**Figure 8.**
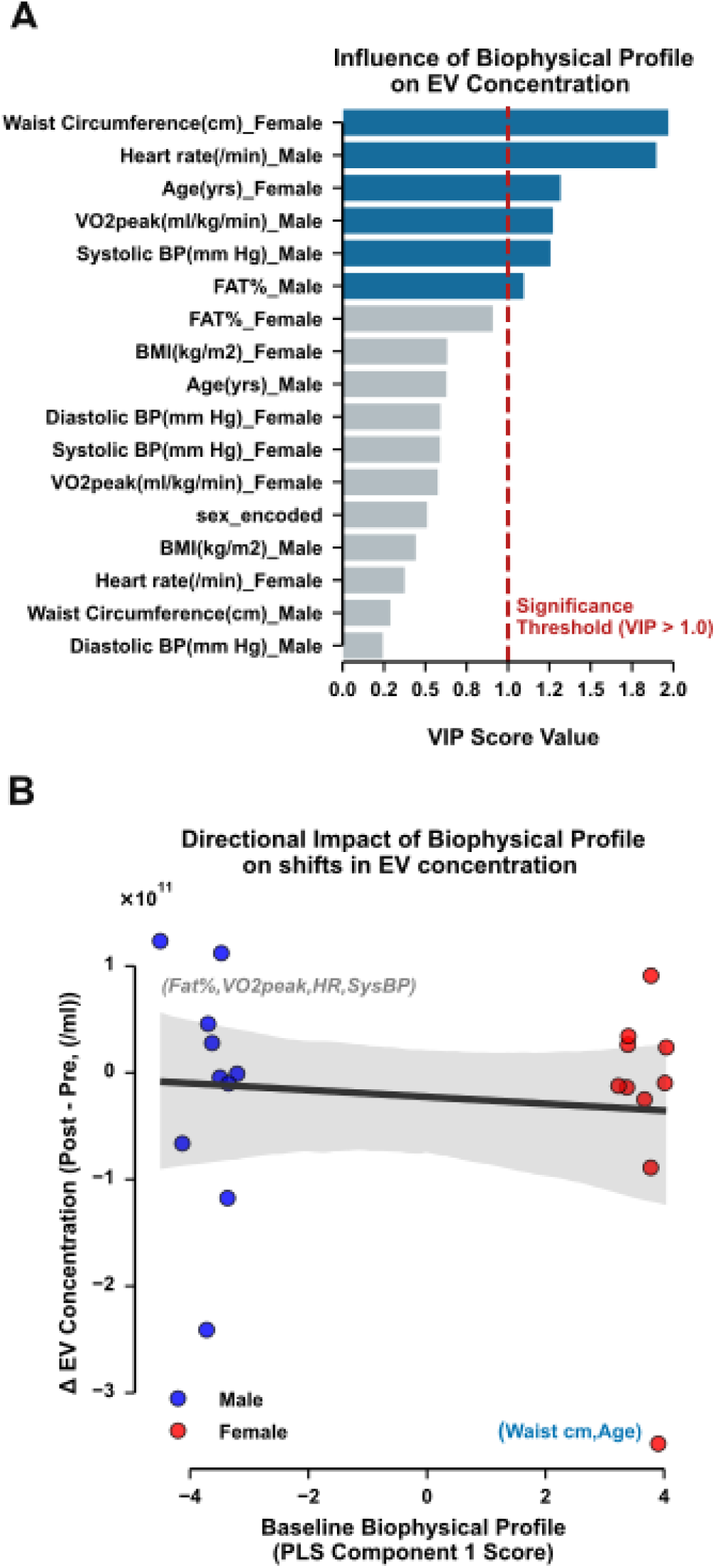
Influence of baseline biophysical and fitness metrics on post-exercise changes in EV concentration. Exploratory partial least squares (PLS) regression analysis (explained cumulative variance R^2^Y = 0.35; internal cross-validation Q^2^ = 0.23). (A) Variable Importance in Projection (VIP) plot showing that waist circumference and age were greater contributors to EV concentration shift (VIP > 1.0) in females, while body fat percentage, VO₂max, systolic blood pressure, and heart rate were more contributory in males. (B) Scatter plot of shift in EV concentration (baseline-adjusted average) against PLS component 1 scores, showing a marginal relationship between both female and male baseline biophysical and fitness profile and shift in EV concentration. Sex separation is based on the weight and direction of their baseline biophysical phenotype in PLS component 1 which is reflective of sex differences at baseline.

**Figure 9.**
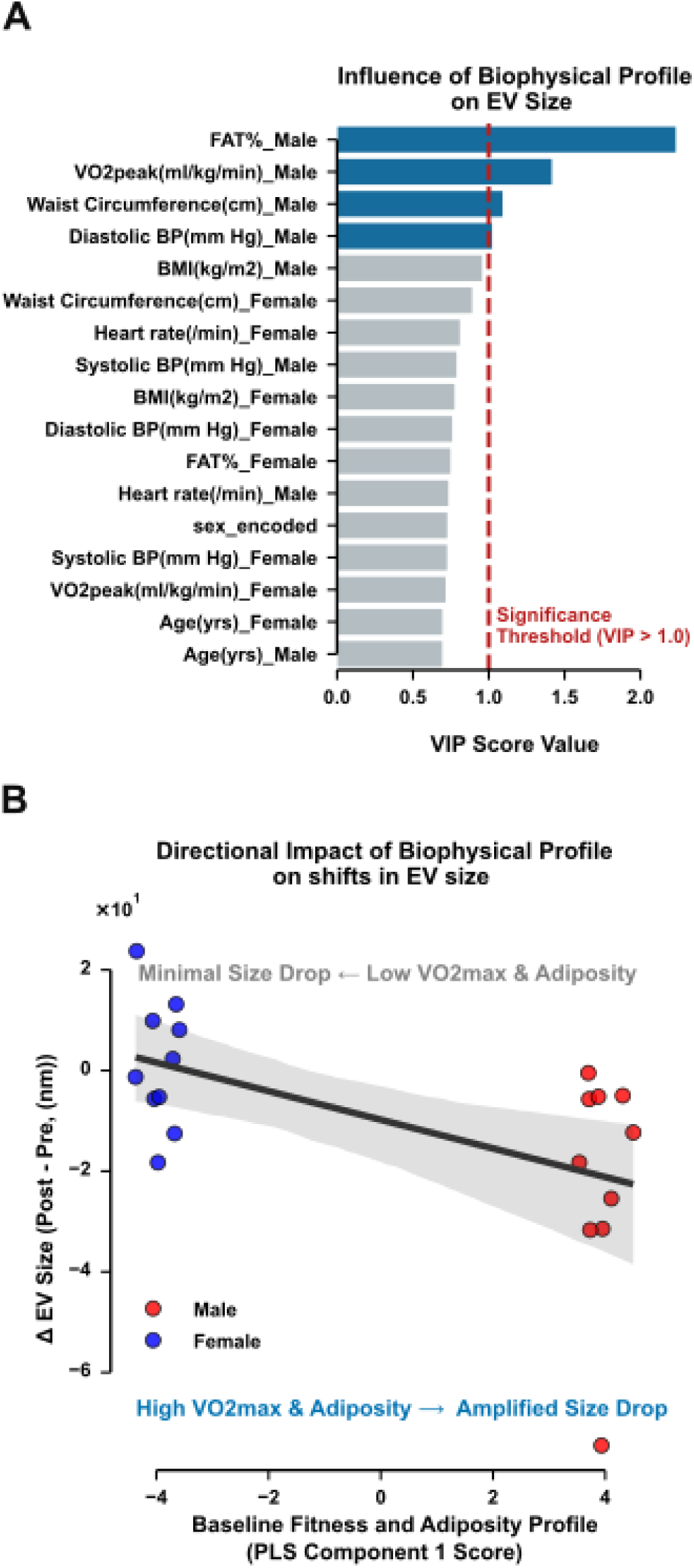
Influence of baseline biophysical and fitness metrics on post-exercise changes in EV size. Exploratory partial least squares (PLS) regression analysis (explained cumulative variance R^2^Y = 0.56; internal cross-validation Q^2^ = 0.36). (A) Variable Importance in Projection (VIP) plot showing that body fat percentage, VO₂max, waist circumference, and diastolic blood pressure were greater contributors to EV size shift (VIP > 1.0) in males only. (B) Scatter plot of shift in EV size (baseline-adjusted average) against PLS component 1 scores, showing an inverse relationship between male baseline adiposities and fitness profile and the magnitude of EV size reduction. Sex separation is based on the weight and direction of their baseline biophysical phenotype in PLS component 1 which is reflective of sex differences at baseline.

## DISCUSSION

In this study, we have investigated the serum responses upon acute exercise in a cohort of healthy men and women. Overall, acute vigorous cycling exercise did not exert a significant main temporal effect on circulating EV concentration or size. However, at the one-hour mark, there was a transient shift towards smaller-sized EVs. This trajectory was indifferent in either sex even though males had on average a lower EV size compared to females’ post-exercise. EV size and concentration were consistently and inversely related across all time points and in both sexes, suggesting a fundamental biophysical property of the circulating EV pool that is independent of the exercise stimulus. Except for Tumour necrosis factor receptor superfamily member 1B (TNFRSF1B/TNFR2), temporal alterations in EV cargo proteins began showing considerable decrease after 3 minutes post-exercise regardless of sex (main effect of time), and most of the proteins were related to blood homeostasis pathways. In contrast, nominal sex divergent proteins (main effect of group x time) increased in males compared to females especially at 2 h post-exercise and were related to innate immune regulation. In parallel, temporal alterations in cytokines showed an increase at 3 minutes after which they began to decrease. VEGF-D was the only cytokine exhibiting nominal sex-divergent responsiveness to exercise. Sex difference in baseline biophysical metrics is likely a contributory factor to post-exercise EV size shifts but marginal to EV concentration shifts, with males likely to have a greater shift towards smaller EVs, an effect plausibly modulated by individual adiposity and cardiorespiratory fitness (Conkright et al., 2022).

Before interpreting exercise-induced changes, EV enrichment in the SEC-isolated samples assessed in a subset of donor sera, and compared with plain baseline serum from four selected participants (two male, two female). Tetraspanin signal, predominantly CD9, was enriched in SEC-EV samples than in serum in all four participants, supporting successful EV enrichment by SEC. Another tetraspanin, CD81, signal was low in all samples. This is consistent with the known heterogeneity of tetraspanin composition across EV subpopulations and individuals (Mizenko et al., 2021), although lower antibody sensitivity in this assay cannot be excluded. Together with NTA, TEM and proteomic characterisation, these data support the EV identity of the SEC-isolated material.

Transient post-exercise shift in EV size occurred without a corresponding shift in EV concentration. Depending on the exercise protocol, the effect on EV concentration is generally considered to vary (Boulestreau et al., 2026). It is reported that acute resistance exercise does not alter EV concentration in untrained participants, whereas endurance exercise increases it (Conkright et al., 2022). In contrast, our findings showed that mean EV concentration remained unchanged in both sexes, despite a transient decrease in EV size at 1-hour post-exercise. These observations may reflect EV size substitution and shifts in plasma volume rather than a net change in EV output. By size substitution, exercise may cause a transient clearance of larger-sized EVs from the circulation in exchange for smaller EVs, resulting in no net temporal change in concentration. In line with this finding, another study had reported that EV-associated histones in response to cellular stress enhance vesicle secretion with a shift towards a population of smaller-sized EVs (Singh et al., 2025). Mechanistically, stressed cells were shown to secrete more EVs that were smaller in size and enriched in membrane-associated histones, with histone routing to the vesicle membrane occurring via both ESCRT-dependent and ESCRT-independent pathways (Singh et al., 2025). Our finding that changes in EV size inversely correlated with histone H2A is consistent with this report and may explain at the molecular level the general size shift observed. However, the fate of substituted EVs remains unclear and would require further elucidation.

Sweating during exercise can cause shifts in plasma volume leading to haemoconcentration (Zouhal et al., 2023); and consequently, an initial increase in EV concentration. However, this can trigger a compensatory haemodilution to restore plasma volume post-exercise and may thereby maintain EV concentration (Komka et al., 2022). The inverse relationship between EV concentration and size in our study indicates that higher concentration of EVs is predominantly composed of smaller vesicles and vice versa. This aligns with the positively skewed EV size distribution observed. While EV size trajectory in response to exercise was similar in both sexes, the overall sex difference may still be reflective of their inherent differences in baseline biophysical and fitness metrics, hormones, and muscle fibre types which are independent of the exercise protocol (Nuzzo, 2023).

Temporally altered EV cargo proteins and cytokines were enriched in blood homeostasis related pathways, consistent with the known abundance of circulating EVs interacting with or derived from platelets (Brahmer et al., 2019). However, besides platelets, other sources of secreted EVs are widely reported to include adipose tissue, liver, lymphocytes, and endothelial cells (Nederveen et al., 2021). While skeletal muscle makes up about a third of total body weight, it is still considered a minor contributor to secreted EVs (1-5%; (Brahmer et al., 2019). Among the haemostatic pathways, those related to fibrin clot formation, platelet activation and aggregation, integrin, tyrosine-kinase, and VEGF signalling were the most significantly enriched, suggesting that EVs play a significant role in blood homeostasis.

Studies have reported an increase in coagulative properties following exercise (Kumar et al., 2024; N. Li et al., 2007). In tandem, temporal findings from our proteomic analysis showed an initial increase followed by a decrease in prothrombotic proteins such as platelet glycoproteins, ITGA2B, and prothrombin after 3 minutes post-exercise. However, our findings may be more reflective of their increase for use in coagulative processes during exercise and a gradual resolution post-exercise. In parallel, cytokines involved in platelet adhesion and aggregation, including ICAM-1, VCAM-1, VEGF-D, and PlGF, were also decreased after 3min post-exercise. Conversely, TNF-α which exerts procoagulant effects on the endothelium depend on TNFR2 signalling in experimental models (Pircher et al., 2012), and the temporal elevation of TNFRSF1B/TNFR2 in males may therefore reflect a sex-related difference in the TNF-α-responsive component of the post-exercise haemostatic milieu. This interpretation should be treated with caution, as circulating and EV-associated TNF receptors may act as decoys that attenuate rather than enhance TNF-α signalling, and no coagulation outcomes were assessed in the present study.

During exercise, the role of EVs in coagulation is linked to exposure of membrane phosphatidylserine (PS) with or without tissue factor (TF), which serves as a catalytic surface facilitating the assembly of clotting factors (Lalic-Cosic et al., 2021) and is further amplified by endothelial activation from mechanical shear stress and haemoconcentration during exercise (Chalkias, 2023; Zouhal et al., 2023). Notably, ITGA2B (integrin alpha-IIb, CD41) pairs with integrin beta-3 to form the glycoprotein IIb/IIIa (GPIIb/IIIa) complex, the principal platelet fibrinogen receptor and the final common pathway for platelet aggregation (Coller & Shattil, 2008). The presence of ITGA2B among the temporally altered EV protein cargoes that correlated with cytokines may therefore indicate a platelet-associated EV component in the response to exercise. However, platelet-derived EVs are released *ex vivo* during clotting of serum samples (Małys et al., 2023; Zhang et al., 2022); therefore, platelet-associated proteins such as ITGA2B, VWF and F2 are likely to reflect, at least in part, coagulation during sample processing rather than in vivo release. As all samples were collected and processed under the same study protocol, this would be expected to affect all time points similarly; nevertheless, exercise-related changes in these proteins should be interpreted with caution.

Exercise induced sex-divergent response of the EV-associated immune proteome, representing one of the most biologically novel finding of this study. Among the 19 nominally significant proteins with sex-divergent temporal patterns, several were notably increased in males at the 2 h post-exercise mark compared to females. Those of immunological importance include TNFRSF1B/TNFR2, a TNF-alpha binding receptor that, unlike its counterpart TNFR1, lacks a death domain and predominantly activates non-canonical NF-κB and PI3K/Akt pathways, promoting cell survival, immune regulation, and tissue regeneration (Gough & Myles, 2020). This signalling profile underlies its reported anti-tumorigenic properties and its emerging interest as a target in cancer immunotherapy (Vanamee & Faustman, 2017). The greater post-exercise upregulation of TNFR2 in males may reflect a sex-specific mobilisation of immune-modulatory EV cargo with potential implications for exercise-induced cancer surveillance and immune regulation. Although this interpretation warrants functional validation, it is consistent with recent evidence that exercise-induced EVs can directly induce apoptosis in human colorectal cancer cells in an intensity-dependent manner (Ozerklig et al., 2025). Lipopolysaccharide-binding protein and low-affinity Ig gamma Fc-region receptor III-A were also among the upregulated proteins in males, suggesting sex-divergent activation of innate immune pattern recognition and antibody-mediated effector responses. Additionally, ADP-ribosyl cyclase 2, a membrane ectoenzyme regulating intracellular calcium signalling and NAD⁺ metabolism with established roles in myeloid cell activation, showed one of the strongest male-biased increases at 2 hours post-exercise. One interesting protein hit, also more prominent upregulation in males at 2 hours, was a transcription factor retinoblastoma-associated KRAB zinc finger protein 2 RBAK. As a nuclear transcriptional repression protein, it/they are typically understudied proteins in EVs, though the presence of transcription factors (TF) in EVs and transfer to recipient cells is reported (Zhou et al., 2018). What makes the RBAK interesting in this dataset, is its reported function to bind to retinoblastoma protein to co-repress E2F1-promoter leading to cell cycle or apoptosis inhibition (Weintraub et al., 1995). With the potential to be up taken in recipient cells, RBAK could mediate the repression of genes involved in cell division and replication in target cells and thus potentially coregulate this process, making it an interesting target for therapeutical inhibition of proliferation. Notably, the proteins exhibiting the most robust between-sex differences at this time point in post-hoc analysis, Neogenin, Contactin-1, and Vasorin, extend the sex-divergent EV signature beyond classical innate immunity towards neural and vascular signalling. Neogenin is a multifunctional immunoglobulin superfamily receptor for netrins and repulsive guidance molecules that governs axon guidance and neuronal differentiation (Wilson & Key, 2007). It is additionally implicated in the regulation of leukocyte recruitment and the active resolution of inflammation, with Neogenin deficiency promoting neutrophil apoptosis, macrophage efferocytosis, and biosynthesis of specialised pro-resolving mediators (Schlegel et al., 2018). Contactin-1 is a neural cell adhesion molecule enriched at the paranodes of myelinated axons and a recognised target antigen in autoimmune nodopathies (Querol et al., 2013), whereas Vasorin is a transmembrane protein that binds transforming growth factor-β and modulates the arterial response to injury (Ikeda et al., 2004), and which additionally protects cells against tumour necrosis factor-α- and hypoxia-induced apoptosis by suppressing reactive oxygen species production (Choksi et al., 2011). The male-biased enrichment of these neural adhesion and guidance proteins in post-exercise EV cargo suggests that exercise-induced EVs may transmit not only immune but also neurovascular signals, a possibility developed further below in the context of IL-4 and IL-13 signalling. The greater upregulation of these proteins in male may be partly related to the more pronounced post-exercise shift towards smaller EVs observed in males, as smaller EVs have been associated with distinct cargo profiles and may preferentially carry immune-modulatory proteins (Haraszti et al., 2016). Sex differences in innate immune EV responses to exercise have been reported in older adults (Garza et al., 2025) and noted in reviews of sex differences in immune function following aerobic exercise (Gillum et al., 2011), supporting the biological plausibility of our findings.

Beyond their role in innate immunity, the IL-4 and IL-13 signalling pathways enriched in the sex-divergent EV protein set carry particular relevance from both immunological and neuroimmunological perspectives. IL-4 and IL-13 are canonical type 2 cytokines with well-established roles in anti-inflammatory polarisation of macrophages and microglia and suppression of pro-inflammatory signalling (Kwon & Koh, 2020; Shi et al., 2025). Importantly, IL-4 signalling has been increasingly recognised as a key mediator of neuroprotection and neuroinflammation regulation, with evidence demonstrating that exercise-induced upregulation of IL-4 promotes the transition of microglia from a pro-inflammatory to an anti-inflammatory phenotype, supporting neurological recovery and limiting neuroinflammatory cascades (Lu et al., 2021). These neuroprotective effects of IL-4 are consistent with the well-documented inverse association between regular physical activity and the risk of neurodegenerative disorders including Alzheimer’s disease (Iso-Markku et al., 2022), and with evidence that sex-specific differences in immune and CNS responses to exercise may partly mediate exercise benefits on brain health (Cortes & De Miguel, 2022). The enrichment of IL-4 and IL-13 signalling pathways in exercise-responsive EV cargo particularly in a sex-divergent pattern raises the possibility that EVs may serve as carriers of neuroimmunological signals following vigorous exercise, potentially contributing to the neuroprotective benefits of physical activity. In parallel, the nominal sex differences observed in VEGF-D responsiveness reflect systemic inflammatory and vascular response to the vigorous exercise stimulus. This combined with the sex-divergent EV immune cargo, suggest that males and females mount qualitatively different systemic immune responses to vigorous exercise, with males exhibiting a more amplified inflammatory signature. EV-mediated intercellular communication may contribute to these sex-specific immune responses, as EVs can travel over long distances and traverse biological barriers to interact with target cells at a high specificity (Simeone et al., 2020) while carrying cargoes that may be derived from cells involved in innate or acquired immunity (Buzas, 2023). Together, these findings position exercise-induced EVs as potentially sex-sensitive carriers of immune and neuroimmunological signals, supporting their broader potential as biomarkers of physiological adaptation and immune regulation.

Sex differences in baseline biophysical and fitness metrics are more likely modulators of post-exercise EV size shifts compared to EV concentration shift. The inverse relationship between shifts in EV size and PLS component 1 which was dominated by male’s baseline adiposity, VO2max, waist circumference, and diastolic BP suggests that collectively these metrics are likely associated together in a manner that amplifies post-exercise shift towards smaller EVs. In tandem, our RM ANCOVA post-hoc analysis of EV size showed a transient drop at the 1 h timepoint, which was more pronounced in males. Also, our proteomic and cytokine analysis showed that beyond 3 minutes post-exercise, there was a corresponding decrease in prothrombotic EV cargo proteins. These findings suggest that changes in EV dynamics and cargoes have more implications in male haemostatic processes compared to female’s post-exercise. While the combined effect of adiposity and VO2max (fitness) associated with greater drop in EV size, studies have shown that obese males may be more likely at heightened risk of a transient hypercoagulable state in the immediate post-exercise period due to evidence that higher adiposity is associated with chronic inflammatory state that potentiates hypercoagulability (Bertaggia Calderara et al., 2020; Campello et al., 2015; Valero et al., 2026). However, our findings suggest that improved VO2max among men with higher adiposity may reduce this risk of hypercoagulation associated with adiposity. The amplification of EV size shifts in male, combined with the sex-divergent immune protein cargo discussed above, suggests that baseline metabolic and fitness metrics may shape not only the physical properties but also the molecular composition of exercise-induced EVs. Biophysical and fitness metrics had a marginal relationship with post-exercise changes in EV concentration in both sexes, consistent with the sex-related observations from our repeated-measures ANCOVA. These exploratory PLS findings, though informative, warrant further validation in larger and more diverse cohorts (Supplementary Figures 5).

In conclusion, post-exercise EV temporal changes likely reflect qualitative rather than quantitative changes of the EV pool, which were similar in both sexes. Independent of sex, platelet-associated EV cargo proteins, possibly used up during exercise, decreased over time and correlated temporally with vascular and inflammatory cytokines and blood cell counts, indicating a shared haemostatic response in male and female participants. In contrast, nominally sex-divergent EV cargo proteins, including Neogenin, Contactin-1, Vasorin, ADP-ribosyl cyclase 2 and TNFR2, were higher in males at 2 h post-exercise and were enriched in innate immune pathways, including IL-4 and IL-13 signalling. This suggests that exercise-induced EVs may carry both immune and neurovascular signals. Males also showed a smaller EV size and higher levels of vascular and inflammatory markers across the post-exercise period, and exploratory analyses suggested that baseline adiposity and cardiorespiratory fitness shape EV size shifts, mostly in males. Together, these findings position circulating EVs as dynamic, sex-sensitive carriers of exercise-induced systemic signals. Given the modest sample size and the exploratory nature of the sex comparisons, larger cohorts and functional validation of EV cargo are needed to establish their roles in cardiometabolic disease prevention, cancer surveillance and neuroprotection.

### Methodological considerations, including strengths and limitations of the study

The serum samples analysed here derived from a parent study with a sex-balanced cohort of healthy adults, an intensity-controlled exercise protocol (30 min cycling including 25 min at 70% VO₂max, confirmed by prior incremental testing), and serial venous sampling at four time points (Koivula et al., 2025). Circulating cytokines were quantified in parallel using a 39-plex immunoassay performed directly from serum, independently of the SEC workflow, providing a systemic immune context alongside the EV proteomic data. A fixed volume of serum was used for every EV isolation and every cytokine measurement, ensuring identical analytical input across participants and time points. Measuring EV physical properties, cargo proteomics, cytokine profiles, and blood cell parameters in the same participants and at the same time points allowed correlative analyses across these levels.

Several aspects of the study design warrant consideration. The cohort comprised 20 participants, and the sex-stratified comparisons were therefore based on 10 participants per group, limiting statistical power and rendering the sex-specific findings exploratory rather than confirmatory. Consistent with this, most of the sex-divergent proteins reached nominal but not FDR-adjusted significance. Menstrual cycle phase was not documented and hormonal contraceptive use was not controlled for, and both are known to influence circulating immune and inflammatory markers; the sex differences reported here may therefore reflect hormonal status in addition to biological sex. All EV and cytokine values are expressed per unit volume of serum and were not corrected for exercise-induced changes in plasma volume, which in this cohort fell by approximately 12% in males and 15% in females immediately post-exercise before returning towards baseline (Koivula et al., 2025). Although no significant sex difference in plasma volume change was observed, haemoconcentration may have contributed to the apparent magnitude of the post-exercise changes, particularly at the 3-minute time point. Finally, a single exercise modality, intensity, and duration were studied in young, physically active adults, and the 2-hour follow-up window does not capture later phases of the recovery response. The extent to which these findings generalise to other exercise protocols, populations, and time courses remains to be established.

Size-exclusion chromatography does not exclusively isolate EVs, and co-isolation of circulating particles such as lipoproteins and soluble protein complexes is likely to occur. Lipoproteins, in particular, overlap in size with small EVs and may co-elute within similar fractions. To ensure sufficient material for downstream analyses, consecutive EV-enriched fractions were pooled prior to proteomic measurement. While this enhances analytical sensitivity, it may reduce resolution across individual fractions and obscure differences between EV subpopulations. Later-eluting fractions enriched in soluble proteins were excluded to minimize contamination. Collectively, these considerations indicate that the proteomic profiles derived from SEC fractions likely represent a combination of EV-associated and co-isolated circulating components and should be interpreted accordingly.

The BSFIA used to verify EV enrichment also has limitations. The analysis was performed in a subset of four participants, with technical duplicates. Serum and EV samples were not matched for total protein, so the comparison indicates relative rather than quantitative enrichment. In addition, values were normalised within each participant, which precludes comparison of absolute tetraspanin levels between participants or sexes. The BSFIA was therefore used to confirm enrichment rather than to assess exercise-induced changes in tetraspanin abundance.

## Author Contributions

**Nasir Badal**: conceptualisation; data curation; formal analysis; investigation; methodology; visualisation, project administration, writing original draft, writing review and editing. **Ernest Onifade:** data curation; formal data analysis, data visualisation, writing original draft, writing review and editing. **Tiia Koivula**: Sample collection and storage, investigation, review and editing. **Joona Neuvonen:** conceptualisation, data curation, investigation, sample collection and processing, methodology, review and editing. **Eero Rissanen**: study design, conceptualisation, funding acquisition, methodology, writing review and editing. **Saara Hämälistö**: conceptualisation, funding acquisition, supervision, project administration; resources; writing review and editing. **Ilkka Heinonen**: conceptualisation, study design, methodology, project administration, supervision, resources, funding acquisition, review and editing.

## Acknowledgement

We sincerely thank all participants for their valuable time and participation in this study. Mass spectrometry analysis was performed at the Turku Proteomics Facility, University of Turku and Åbo Akademi University, and EV imaging in the Laboratory of Electron Microscopy (Institute of Biomedicine, University of Turku): facilities are supported by Biocenter Finland. We thank Petri Mäkinen and Jarkko Kuivalainen (A.I. Virtanen Institute for Molecular Sciences, University of Eastern Finland) for their assistance with nanoparticle tracking analyses. We also thank Niila Jouppila (Faculty of Medicine and Health Technology, Tampere University) for his assistance with cytokine analysis and reporting.

## Ethics Statement

All applicable international, national and/or institutional guidelines regarding the use of patient material were followed. The use of subject-derived material was under license (ethical number 121/2019) accepted by the Hospital District of South-West Finland. The study followed the principles of the Declaration of Helsinki.

## Data Availability Statement

All raw data analysed in this study is available upon request.

The mass spectrometry proteomics data have been deposited to the ProteomeXchange Consortium via the PRIDE (Perez-Riverol et al., 2025) partner repository with the dataset identifier PXD084654.

Complete statistical outputs, including full lists of proteins and cytokines for all main and interaction effects and the baseline correlation analyses, are available in the interactive GLYMREG EV Study manuscript dashboard: **glymreg-extracellular-vesicle-study · main · app.py**

**Link to python source codes and packages:** https://github.com/ernestonifade/GLYMREG-Extracellular-Vesicle-Study.git

