## Supplemental materials for "Serum responses to acute vigorous intensity exercise: vesicle analysis with an omics approach"

*Shared last authorship

[1]Institute of Biomedicine, University of Turku and FICAN West, Turku, Finland

[2]Turku PET Centre, Turku University Hospital, University of Turku, and Åbo Akademi University, Turku, Finland

[3]Faculty of Sport and Health Sciences, University of Jyväskylä, Jyväskylä, Finland

[4]InFLAMES Flagship and Clinical Neurosciences, Department of Clinical Medicine, University of Turku, Turku, Finland

[5]Neurocenter, Turku University Hospital, Wellbeing Services County of Southwest Finland, Turku, Finland

[6]UKK Institute for Health Promotion Research, Tampere, Finland

[7]Research Unit of Population Health, University of Oulu, Oulu, Finland

**Supplementary Table S1.** Complete list of 39 analytes measured by electrochemiluminescence multiplex immunoassay with lower and upper limits of quantification (LLOQ and ULOQ). Analytes were measured using the V-PLEX Human Biomarker 40-Plex Kit (Meso Scale Discovery, Rockville, MD, USA; cat. no. K15209D), comprising five panels (Proinflammatory Panel 1, Cytokine Panel 1, Chemokine Panel 1, Angiogenesis Panel 1 and Vascular Injury Panel 2; all Human), according to the manufacturer’s instructions.

| S.N. | Analyte | LLOQ (pg/mL) | ULOQ (pg/mL) |
| --- | --- | --- | --- |
| 1 | bFGF | 8.31 | 26,100 |
| 2 | CRP | 14.2 | 196,000 |
| 3 | Eotaxin | 2.83 | 1,480 |
| 4 | Eotaxin-3 | 4.29 | 15,700 |
| 5 | Flt-1 | 3.37 | 10,400 |
| 6 | GM-CSF | 0.314 | 1,080 |
| 7 | ICAM-1 | 4.78 | 50,300 |
| 8 | IFN-γ | 0.874 | 1,350 |
| 9 | IL-1α | 0.257 | 407 |
| 10 | IL-1β | 0.167 | 546 |
| 11 | IL-2 | 0.396 | 1,250 |
| 12 | IL-4 | 0.0591 | 195 |
| 13 | IL-5 | 0.251 | 881 |
| 14 | IL-6 | 0.274 | 809 |
| 15 | IL-7 | 0.292 | 881 |
| 16 | IL-8 | 0.166 | 591 |
| 17 | IL-10 | 0.226 | 375 |
| 18 | IL-12/IL-23p40 | 1.00 | 3,530 |
| 19 | IL-12p70 | 0.149 | 481 |
| 20 | IL-13 | 0.501 | 527 |
| 21 | IL-15 | 0.288 | 821 |
| 22 | IL-16 | 1.04 | 2,990 |
| 23 | IL-17A | 2.01 | 7,360 |
| 24 | IP-10 | 0.501 | 1,800 |
| 25 | MCP-1 | 0.208 | 387 |
| 26 | MCP-4 | 0.123 | 374 |
| 27 | MDC | 2.55 | 4,710 |

| | | | |
|---|---|---|---|
| 28 | MIP-1α | 0.184 | 633 |
| 29 | MIP-1β | 0.288 | 612 |
| 30 | PlGF | 0.584 | 1,210 |
| 31 | SAA | 34.8 | 242,000 |
| 32 | TARC | 0.281 | 778 |
| 33 | TNF-α | 0.157 | 360 |
| 34 | TNF-β | 0.241 | 687 |
| 35 | Tie-2 | 61.1 | 96,900 |
| 36 | VCAM-1 | 10.4 | 49,500 |
| 37 | VEGF | 0.479 | 1,660 |
| 38 | VEGF-C | 32.9 | 39,200 |
| 39 | VEGF-D | 12.2 | 28,400 |

LLOQ = lower limit of quantification; ULOQ = upper limit of quantification. All values in pg/mL. Quantification limits were determined from standard curve analysis using DISCOVERY WORKBENCH 4.0 software (Meso Scale Discovery). IL-8 and VEGF-A are measured on two panels each; values from a single panel are reported, giving 39 unique analytes.

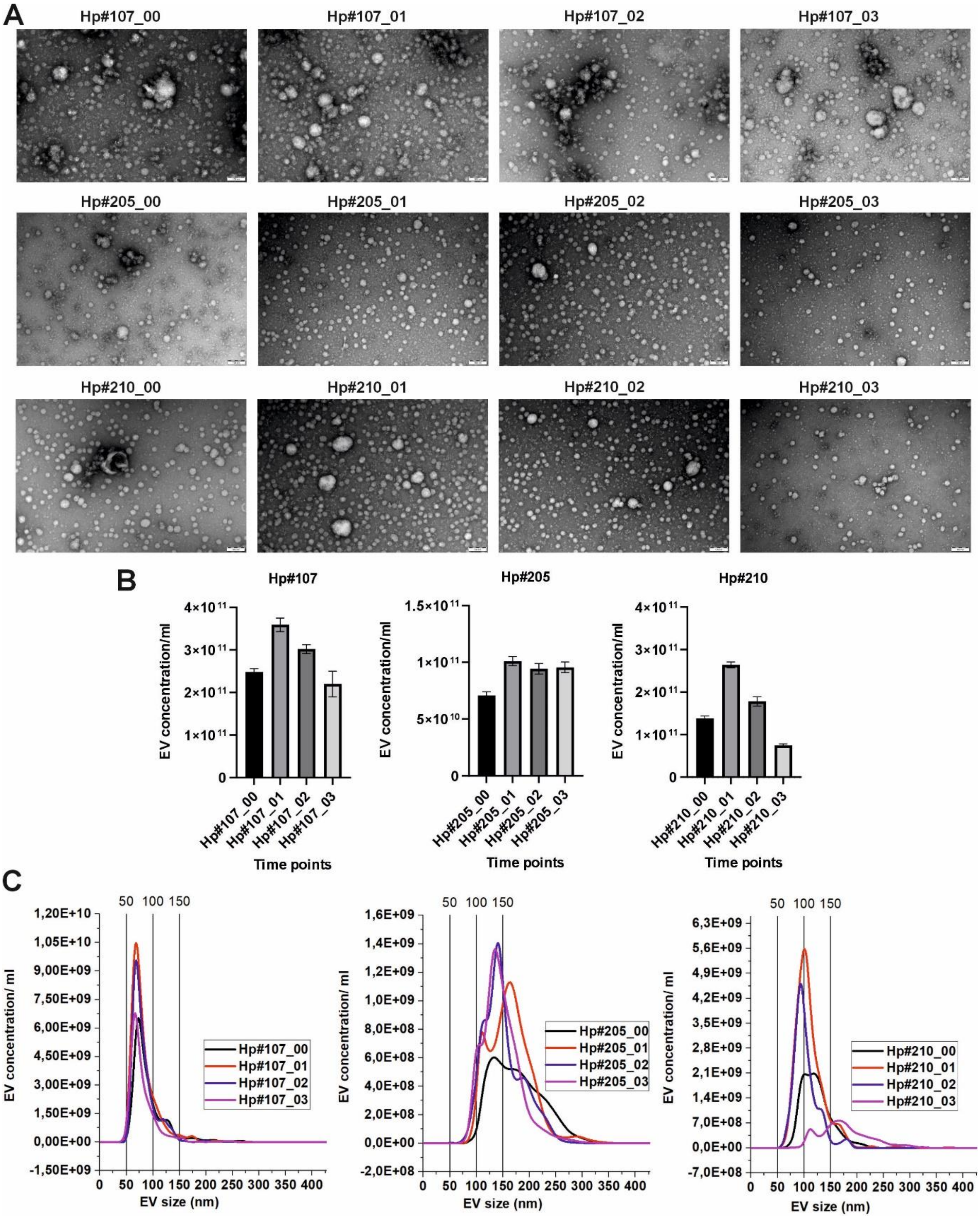


**Supplementary Figure 1. EV physical characteristics and concentration visualisation.** (A) Representative TEM images of negatively stained EV samples from healthy participants Hp#107, Hp#205, and Hp#210 across four time points. The scale bar in TEM images represents 200 nm. (B) Bar graphs showing EV concentrations of the same healthy participants across time points. Error bars represent ±1 standard error of the mean (SEM), coming from 3 consecutive technical video recordings in the same run (captures). (C) NTA size distribution profiles of EVs from the same healthy participants across time points. Hp denotes healthy participants.

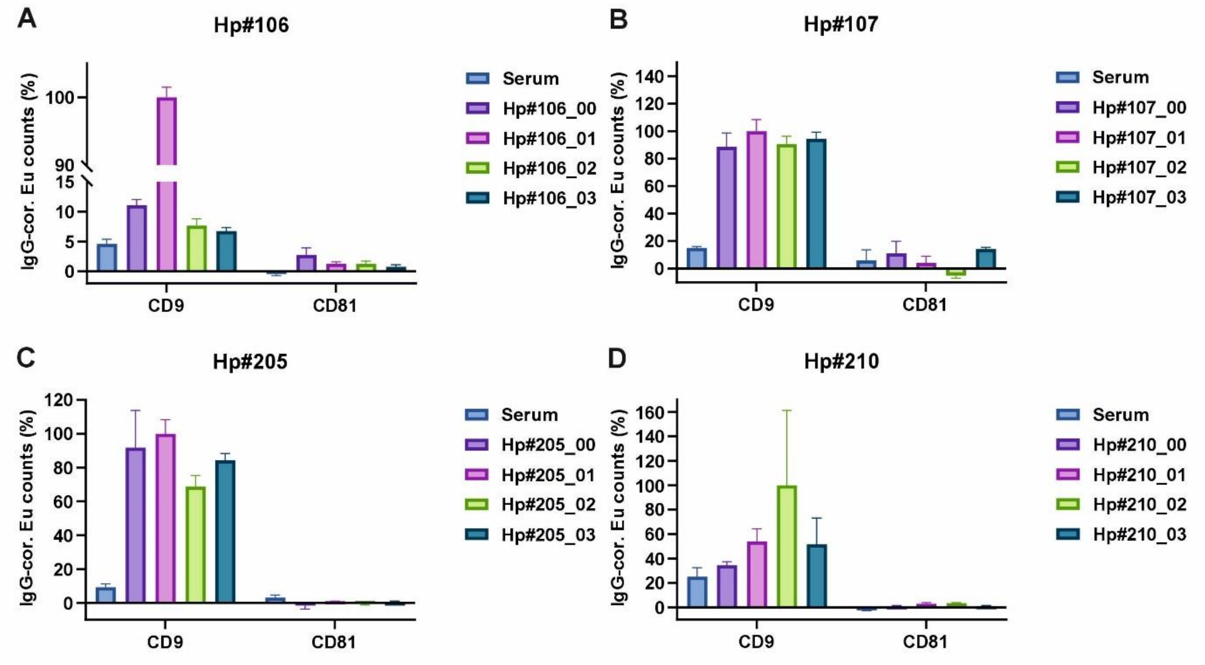


**Supplementary Figure 2. Tetraspanin detection confirms EV enrichment in SEC-isolated serum samples.** CD9 and CD81 signal in SEC-isolated EV samples and plain baseline serum (1 μL per well) from four participants: two men (A, B) and two women (C, D). Values are isotype-corrected and normalised to each participant’s highest value, with 0 taken as 0% and the highest value as 100%. Bars show the mean of technical duplicates, and error bars show the propagated SD. Note: broken y-axis in (A). Eu, europium; EV, extracellular vesicle; SEC, size-exclusion chromatography.

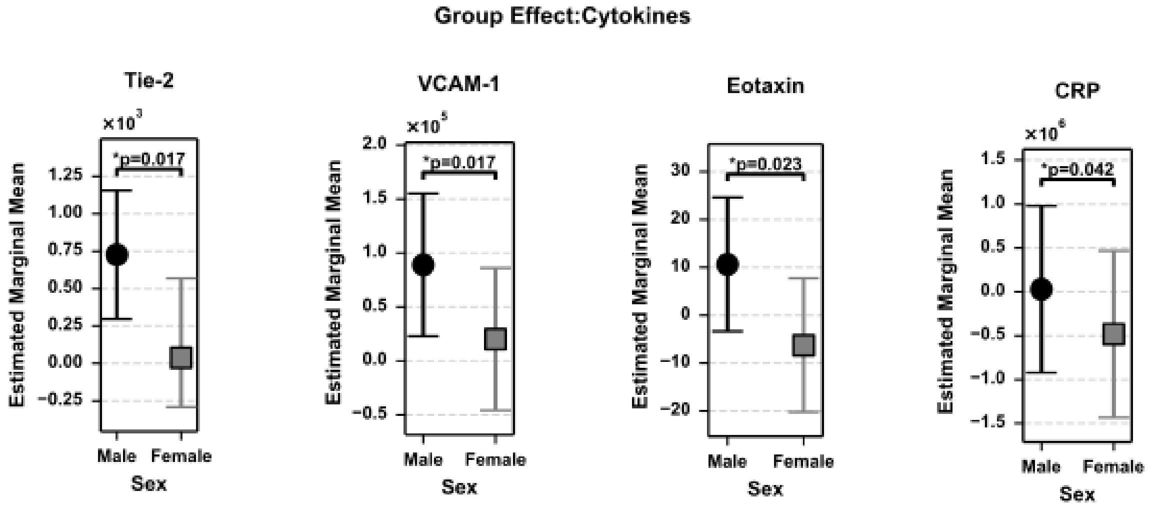


**Supplementary figure 3**. **Main effect of group**. Average levels of soluble factorsVCAM-1, Eotaxin, Tie-2, and CRP in each sex group post-exercise. Males had a significantly (FDR corrected) higher level of soluble factors than females. P values indicate the significance in mean difference between the sex groups

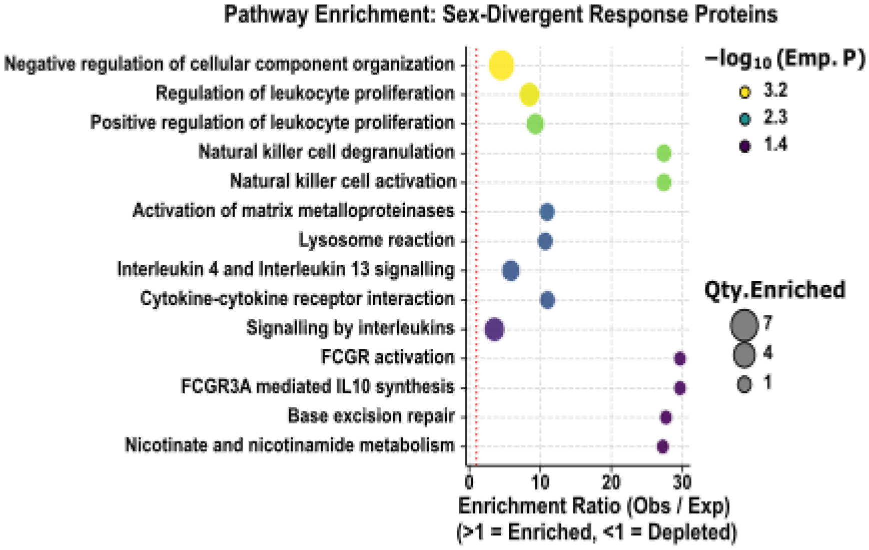


**Supplementary figure 4**. Pathway enrichment analysis of the 19 candidate proteins, showing sex divergence specifically in pathways involved in innate immunity. The legend on the right shows the number of molecules in each signalling pathway represented among the candidate proteins. Bubble size reflects this number, and pathways are ranked vertically by the likelihood of enrichment not occurring by chance (-log10 (Empirical p_value)). Observed count is the actual number of proteins from our differentially expressed list (19) enriched in a specific pathway, while the expected count is the average number found in the pathway by randomly drawing from our background list (518) over multiple Monte Carlo permutations ($N$ = 10,000).

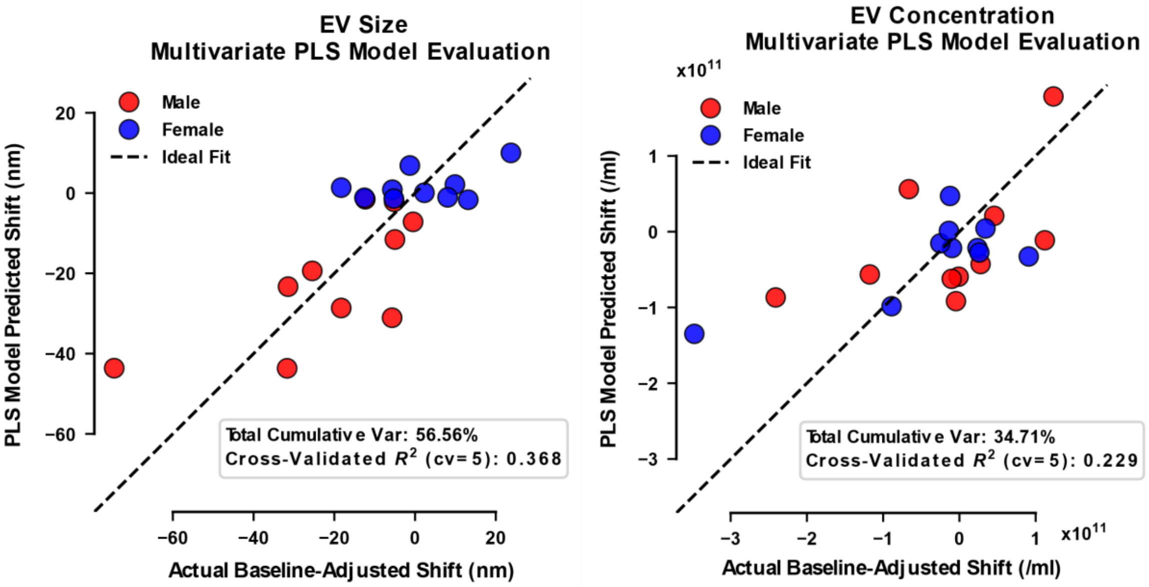

**Supplementary Figure 5: Evaluation of Multivariate PLS models for shifts in EV size and concentration**. A Leave-One-Out Cross-Validation LOOCV identified 2 components as optimal for the models which were subsequently used to characterize the multivariate contribution of baseline biophysical metrics and fitness, with VIP scores used to identify most likely influential predictors. Five-fold cross-validation was then used to perform an internal assessment of predictive performance. The cumulative variance ($R^2Y$) in EV size shift explained by the PLS model was 0.56 (Internal five-fold cross-validation ($Q^2$) = 0.37) with component 1 accounting for 28.85% and component 2 accounting for 27.71% of the variance while, the cumulative variance ($R^2Y$) in EV concentration explained by the model was 0.35 (Internal five-fold cross-validation ($Q^2$) = 0.23) with component 1 accounting for 1.10% and component 2 accounting for 33.61% of the variance. Given the exploratory nature of the analysis and the modest sample size, our PLS estimates should be interpreted cautiously and require confirmation using an external independent, larger cohort.

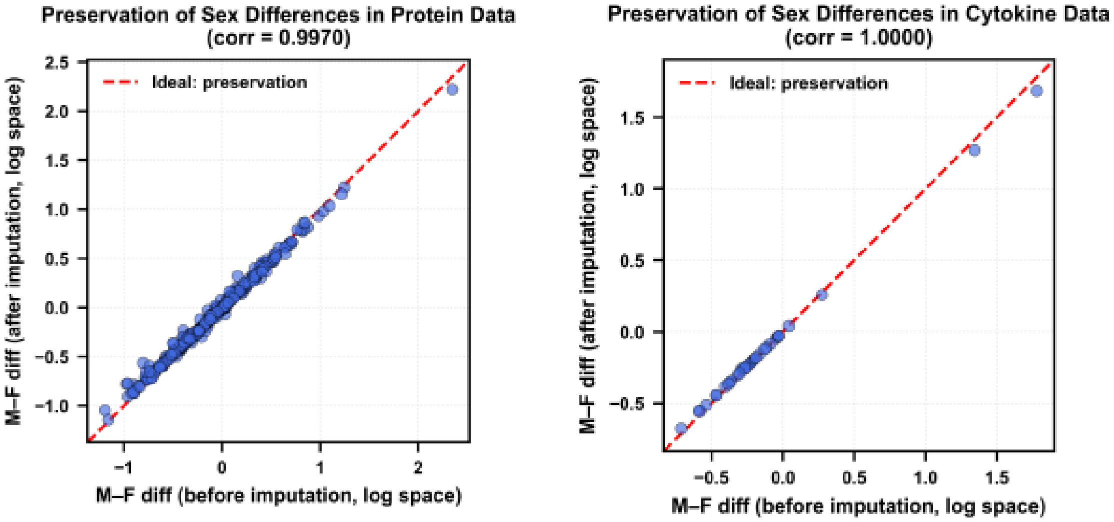


**Supplementary Figure 6. Preservation of sex differences after K Nearest Neighbor (KNN) imputation.** Male-female differences (M-F diff) (log scale) were computed before and after imputation for proteins ($r = 0.997$) and cytokines ($r = 0.998$). Each point represents one protein or cytokine, and the dashed line indicates perfect preservation ($y = x$). Alignment along this line indicates that imputation did not alter the underlying sex-difference structure of the data. The plots shown are those for the 2-hour time point, comparable results were obtained at other time points.
